# Identification of a CD36-family protein required for the CmpL4 mycomembrane assembly pathway in *Corynebacterium glutamicum*

**DOI:** 10.64898/2026.12.12.773571

**Authors:** Wilaysha S. Evans-Oguz, Ophelia Vosshall Lee, Wanassa Beroual, Vincent de Bakker, Thomas G. Bernhardt

**Author notes:** To whom correspondence should be addressed: Thomas G. Bernhardt.

## Abstract

The Mycobacteriales order includes pathogens like *Mycobacterium tuberculosis* and the model organisms *Mycobacterium smegmatis* (*Msmeg*) and *Corynebacterium glutamicum* (*Cglu*). These bacteria surround themselves with a second membrane made of mycolic acids. Assembly of this mycomembrane requires transport of trehalose mycolates from the cytoplasmic membrane where they are produced to the cell surface. The MmpL3 transporter is essential for this process in mycobacteria whereas the related transporters CmpL1 and CmpL4 play partially redundant roles in mycolate transport in *Cglu*. PgfA (MSMEG_0317) was recently identified as an MmpL3 interacting protein that plays an essential role in mycolate transport in mycobacteria. It contains a CD36-family lipid-binding domain and is encoded in a conserved locus along with several genes implicated in mycomembrane assembly. PgfA is the only identifiable CD36-family protein encoded by mycobacteria. Notably, the corresponding gene in the analogous *Cglu* locus encodes LmcA (Cgp_3164), a CD36-family protein previously shown to be required for lipoglycan biogenesis. It has remained unclear whether LmcA functions in mycolate transport like the related mycobacterial PgfA protein. Here, we report the results of a genetic screen that identified a second CD36-like protein encoded by *Cglu* that partners with CmpL4 to promote mycolate transport. Our results indicate that there has been a functional diversification of CD36-family proteins in corynebacteria with LmcA specializing in lipoglycan biogenesis and the newly identified CmpS4 (Cgp_0575) protein playing a conserved role in mycomembrane biogenesis analogous to PgfA.

**IMPORTANCE:** Mycobacteria, corynebacteria, and other members of the Mycobacteriales order are surrounded by a mycomembrane that serves as a permeability barrier to prevent the entry of antibiotics and other toxic molecules. The biogenesis of this unique membrane is incompletely understood despite its importance as a target for anti-tuberculosis therapies. In this report we identify a new factor involved in mycomembrane assembly in the model organism *Corynebacterium glutamicum* (*Cglu*). The results indicate that proteins with CD36-family domains play a conserved and critical role in mycomembrane assembly in the Mycobacteriales order. Thus, these factors represent attractive targets for disrupting mycomembrane biogenesis and further studies of their function will enhance our mechanistic understanding of this fundamental aspect of mycobacterial and corynebacterial cell growth.

## INTRODUCTION

Bacteria belonging to the Mycobacteriales order include pathogens such as *Mycobacterium tuberculosis* (*Mtb*) as well as environmental organisms like *Mycobacterium smegmatis* (*Msmeg*) and *Corynebacterium glutamicum* (*Cglu*). These bacteria surround themselves with a multilayered, lipid-rich cell envelope (**Fig. 1A**) that serves as a barrier to the entry of antibiotics and other toxic molecules (1). Like most bacteria, this envelope is composed of a cytoplasmic membrane encased within a matrix of peptidoglycan (PG). The PG layer is decorated with another glycan polymer called arabinogalactan (AG), which serves as the anchor for a second membrane made of mycolic acid lipids. The inner leaflet of this mycomembrane consists of mycolic acids covalently attached to the termini of the AG polymers. The outer leaflet is formed by noncovalently associated glycolipids such as trehalose monomycolate (TMM) and trehalose dimycolate (TDM) among other species. Biogenesis of the mycomembrane is the target of first-line anti-tuberculosis drugs like isoniazid (2, 3). Therefore, in addition to illuminating a fundamentally important process underlying the growth of Mycobacteriales bacteria, a better understanding of mycomembrane assembly has implications for the development of new treatments for infections with *Mtb* and related organisms.

**Figure 1.**
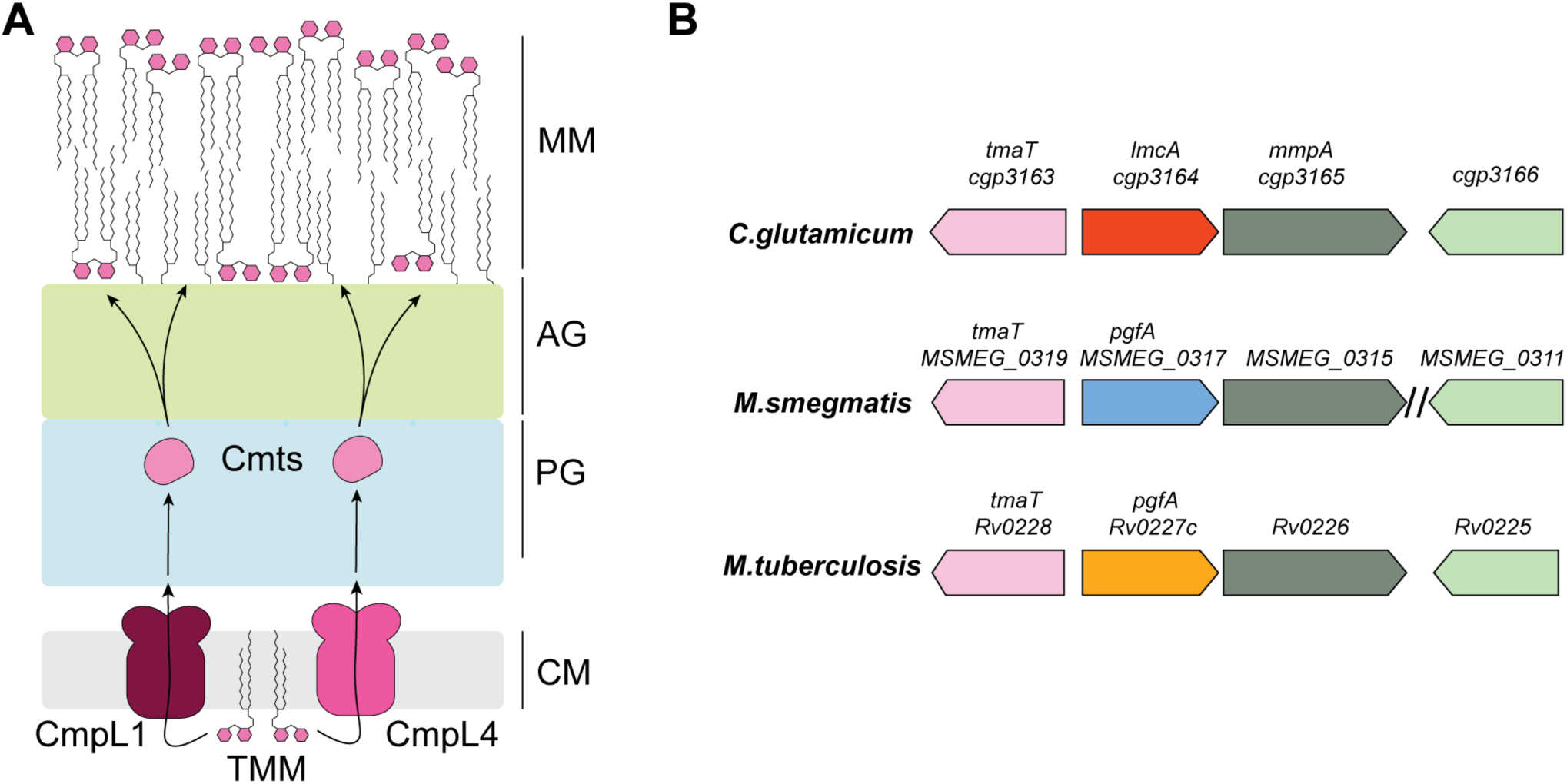
Corynebacterial cell envelope and CD36 family proteins. **(A)** Schematic depicting the *Corynebacterium glutamicum (Cglu)* cell envelope. Pictured are the layers of the envelope, the MmpL3 orthologs CmpL1 and CmpL4, and the periplasmic MTases called Cmts in *Cglu*. Mycolic acids in the form of TMM are illustrated as being transported to the mycomembrane via the CmpLs with the detailed molecular events following these transporters remaining largely unclear. MM, mycomembrane; AG; arabinogalactan; PG, peptidoglycan; CM, cytoplasmic membrane. **(B)** Organization of genes encoding the CD36-family proteins LcmA and PgfA in *Corynebacterium glutamicum, Mycobacterium smegmatis,* and *Mycobacterium tuberculosis*. For the other genes, color coding indicates homology.

Mycomembrane assembly is essential for the growth of mycobacteria, and although it is not essential for *Cglu*, mutants lacking this layer grow extremely poorly (4–6). The major precursor for the mycomembrane is TMM, which is initially formed in the inner leaflet of the cytoplasmic membrane (1). The glycolipid is then thought to be flipped to the outer leaflet of the membrane by transporters in the resistance, nodulation, and division (RND) family (7). In mycobacteria, the essential RND protein MmpL3 (<u>M</u>ycobacterial <u>m</u>embrane <u>p</u>rotein <u>L</u>arge 3) has been implicated in this transport step (5, 8, 9). By contrast, two related RND transporters CmpL1 and CmpL4 (<u>C</u>orynebacterial <u>m</u>embrane <u>p</u>rotein <u>L</u>arge 1 and 4) play partially redundant roles in TMM transport in *Cglu* (5, 6). How TMM is extracted from the outer leaflet of the cytoplasmic membrane following translocation remains unclear but the process may also involve the MmpL/CmpL proteins. Once extracted, the mycolates are thought to be directly or indirectly transferred to mycoloyltransferases (MTases, Ag85 proteins) that subsequently catalyze the mycoloylation of AG and mediate the formation of TDM in the mycomembrane (10, 11).

Several interaction partners for MmpL3 have been identified in mycobacteria that play important yet ill-defined roles in mycomembrane biogenesis. TtfA (MSMEG_0736, Rv0383c) is an interactor that has been found to be essential for TMM transport in both *Msmeg* and *Mtb* (12). The protein consists of an N-terminal transmembrane domain and a cytoplasmic C-terminus. Because the protein is largely cytoplasmic, it has been proposed to link the cytoplasmic steps of TMM synthesis with transport across the membrane, but this activity remains to be demonstrated. Another essential interaction partner for MmpL3 in mycobacteria is the recently identified PgfA protein (MSMEG_0317, Rv0227c) (13). PgfA has two transmembrane domains with an external DUF3068 domain related to the CD36-family/lysosomal inner membrane protein-2 (LIMP-2) domain. Proteins with these beta-rich CD36 domains are widely distributed in biology and play roles in lipid binding and transport (14, 15). Accordingly, PgfA has been shown to bind TMM and to be required for mycomembrane biogenesis (13). Thus, PgfA may serve as an intermediary in the handoff of TMM from MmpL3 to the MTases.

PgfA is encoded in a conserved locus that includes several other genes implicated in mycomembrane assembly such as *tmaT* (MSMEG_0319, Rv0228) and *mtrP* (MSMEG_0310, Rv0224c) (13, 16–18). Notably, *Cglu* also encodes a CD36-family protein called LmcA (Cgp_3164) in the same position as *pgfA* in the analogous corynebacterial locus (19, 20) (**Fig. 1B**). However, LmcA has been found to be required for the biogenesis of the lipoglycans lipomannan and lipoarabinomannan (LM/LAM). Thus, whether CD36-family proteins participate in the assembly of the mycomembrane in corynebacteria as they do in their mycobacterial cousins remains unknown.

Unlike MmpL3, proteins that directly promote the function of the CmpL transporters of *Cglu* have yet to be identified. We therefore took advantage of the redundancy of CmpL1 and CmpL4 to perform a genetic screen for the identification of such factors. The screen identified the CD36-family protein Cgp_0575 as a partner of CmpL4 with a critical role in mycolate transport. We have therefore renamed the protein CmpS4 (<u>C</u>orynebacterial <u>m</u>embrane <u>p</u>rotein <u>S</u>mall 4) to indicate its crucial role in CmpL4 function. Overall, our results indicate that there has been a functional diversification of CD36-like proteins in corynebacteria with LmcA functioning in the biogenesis of LM/LAM and CmpS4 playing a conserved role in mycomembrane biogenesis analogous to PgfA despite the locations of *cmpS4* and *pgfA* in non-syntenic genetic loci.

## RESULTS

### A screen for genes encoding factors that function in the CmpL4 transport pathway

Inactivation of CmpL1 or CmpL4 individually does not impair mycomembrane assembly. However, it has been demonstrated that the simultaneous deletion of both *cmpL1* and *cmpL4* genes results in a TMM synthesis block and a failure in mycomembrane assembly that is associated with poor growth and cell clumping (5). Thus, unlike what has been observed in mycobacteria depleted for MmpL3, mycolic acid synthesis and transport are coupled in *Cglu* in a manner analogous to the coupling of synthesis and transport observed for other mycobacterial lipids such as sulfolipid-1 (21, 22).

We took advantage of the genetic interaction between *cmpL1* and *cmpL4* to screen for factors that function in the CmpL4 mycomembrane biogenesis pathway. Transposon mutant libraries were constructed in wild-type cells or cells deleted for *cmpL1*. Transposon-sequencing (Tn-Seq) analysis was then used to identify genes that displayed a reduction in transposon insertions in the Δ*cmpL1* strain relative to wild-type. Such genes likely cause a severe growth defect when they are inactivated in the absence of CmpL1, a phenotype expected for genes encoding factors that play a critical role in the CmpL4 TMM transport pathway.

### CmpS4 is required for the CmpL4 mycomembrane biogenesis pathway

As an indication the screen was working as intended, the *cmpL4* gene was identified as a being depleted of transposon insertions in the Δ*cmpL1* strain as expected given its known genetic interaction with *cmpL1* (**Fig. 2A-B**). Additionally, several genes recently found to be required for the CmpL4 mycomembrane assembly pathway such as *tmaT* and *aftD* (23) were also identified as being depleted of transposon insertions in the Δ*cmpL1* mutant relative to the wild-type library (**Fig. S1, Data File S1**). Another gene of interest was *cmpS4* (*cgp_0575*). Like the other hits, it was specifically depleted of transposon insertions in the Δ*cmpL1* mutant library (**Fig. 2A**). This genetic interaction was confirmed (**Fig. 2B**). Similar to mutants lacking CmpL1 or CmpL4, deletion of *cmpS4* alone did not result in an observable growth phenotype. However, deletion of *cmpS4* in combination with the deletion of *cmpL1* resulted in a severe growth defect that resembled that of the Δ*cmpL1* Δ*cmpL4* double mutant, and this defect was complemented by ectopic expression of *cmpS4* (**Fig. 2B**). By contrast, cells deleted for both *cmpS4* and *cmpL4* grew normally (**Fig. 2B**). Thus, CmpS4 has the phenotypic signature of a factor required for CmpL4 function.

**Figure 2.**
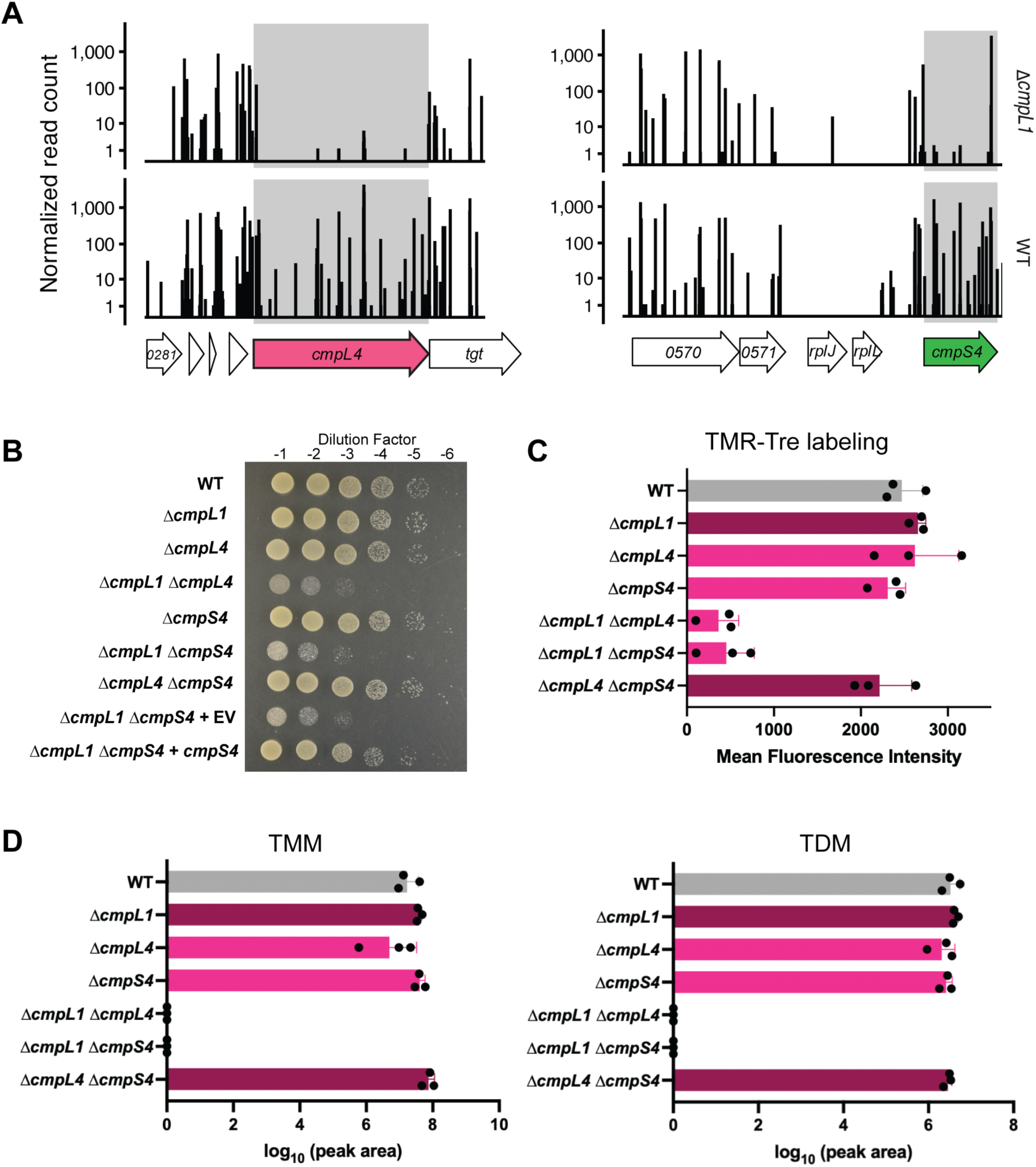
CmpS4 is required for the function of the CmpL4 pathway. **(A)** Profiles of transposon insertions in *cmpL4* and *cmpS4* (*cgp_0575*) genetic loci for transposon libraries prepared in WT and Δ*cmpL1* cells. **(B)** Overnight cultures of the indicated strains were normalized for optical density, serially diluted, and aliquots of each dilution were spotted onto BHIS agar plates. Plates were incubated at 30°C for 20 hours before being photographed. **(C)** Measurement of 6-TAMRA-Trehalose (TMR-Tre) incorporation. Prior to measurement, cells grown to early log (OD_600_ ∼ 0.3), washed twice with 1X PBS, and added to medium supplemented with 100 µM 6-TMR-Tre for 30 min in the dark at room temperature. Following probe treatment, samples were washed twice with 1X PBS before being resuspended 200 µL of 1X PBS and placed in a plate reader for fluorescence measurement. **(D)** LC-MS analysis of TMM and TDM levels. For C and D, results show the individual measurements (points) and the mean (bar) for biological triplicate measurements. Error bars show the standard error of the mean.

To further investigate the possible role of CmpS4 in mycolic acid transport, we monitored the effect of its inactivation using 6-TAMRA-trehalose (6-TMR-Tre) labeling. This fluorescent dye is mycoloylated in the mycomembrane by MTases and thus its incorporation into cells serves as a proxy for mycomembrane biogenesis (24). Mirroring the growth of cells on agar medium, deletion of *cmpS4* alone did not significantly affect 6-TMR-Tre labeling (**Fig. 2C**). However, the simultaneous inactivation of CmpS4 and CmpL1 but not CmpS4 and CmpL4 led to a dramatic reduction in 6-TMR-Tre incorporation comparable to that of the Δ*cmpL1* Δ*cmpL4* double mutant (**Fig. 2C**). In addition to the 6-TMR-Tre labeling, liquid-chromatography coupled with mass spectrometry (LC-MS) analysis of total lipid extractions was used to assess the formation of TMM and TDM in mutant cells. The relative abundance of these lipids did not change appreciably in cells individually defective for CmpS4, CmpL1, or CmpL4, but they were dramatically reduced in cells lacking CmpS4 and CmpL1 (**Fig. 2D**). Like cells lacking CmpL1 and CmpL4, the Δ*cmpS4* Δ*cmpL1* double mutant fails to produce appreciable quantities of the mycolate lipids (**Fig. 2D**), suggesting a coupling of mycolic acid synthesis and transport. We infer from these results that CmpS4 is required for mycolate transport via the CmpL4 pathway.

### CmpS4 and LmcA play distinct roles in envelope biogenesis

CmpS4 is predicted to share a similar membrane topology and structure with PgfA from mycobacteria and LmcA from *Cglu* (**Fig. 3A**). These proteins are predicted to have two transmembrane domains and an extracytoplasmic domain belonging to the CD36-family of lipid-binding proteins. Although LmcA is encoded at the same position as PgfA within a conserved genetic locus implicated in mycolic acid transport (**Fig. 1B**), it has been shown to be required for proper LM/LAM biogenesis in *Cglu* (20). Whether it also participates in mycomembrane assembly has remained unclear.

**Figure 3.**
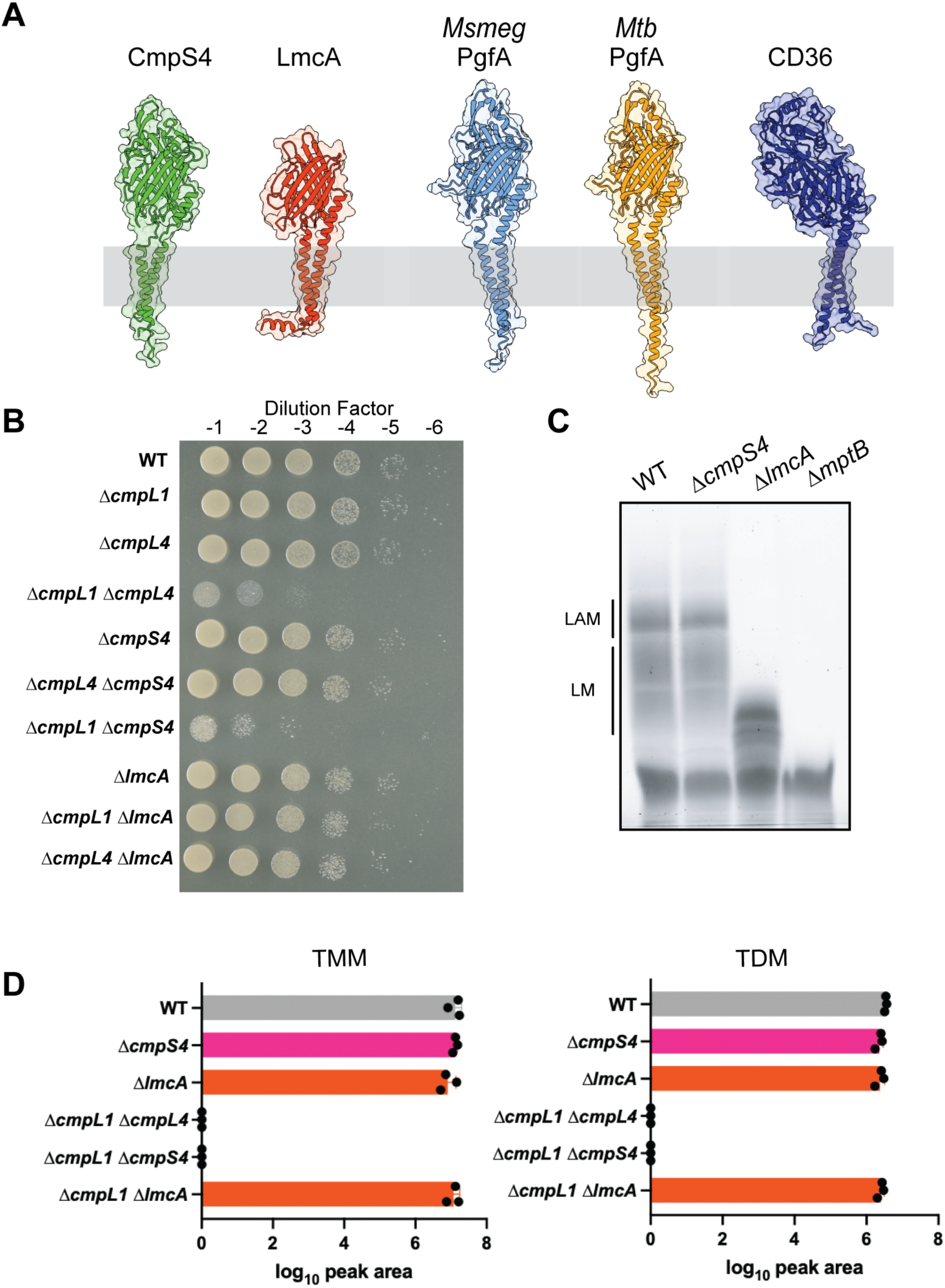
CmpS4 and LmcA have distinct roles in envelope assembly. **(A)** AlphaFold3 predicted structures of CD36-family proteins in *Cglu, Msmeg, Mtb, and H. sapiens.* Models shown have the highest pLDDT score of all five models generated per protein. **(B)** Overnight cultures of the indicated strains were normalized for optical density, serially diluted, and aliquots of each dilution were spotted onto BHIS agar plates. Plates were incubated at 30°C for 20 hours before being photographed. **(C)** Analysis of LM/LAM synthesis. Cell lysates of the indicated strains were prepared, separated via SDS-PAGE, and LM/LAM visualized with a ProQ Emerald staining kit. Cells lacking the LM/LAM synthesis protein MptB were used as a control. **(D)** LC-MS analysis of TMM and TDM levels. Results show the individual measurements (points) and the mean (bar) for biological triplicate measurements. Error bars show the standard error of the mean.

Notably, our Tn-Seq analysis did not identify a genetic interaction between *lmcA* and *cmpL1* (**Fig. S2**), providing evidence that LmcA may not function in mycomembrane biogenesis. A single *lmcA* deletion also was not previously found to display a defect in envelope lipid composition consistent with a mycolic acid transport defect (20), but this would be the expected result if LmcA were to function in only one of the two mycomembrane biogenesis pathways active in *Cglu* due to CmpL1 and CmpL4 redundancy. To further investigate a possible role for LmcA in mycolate transport, a deletion allele of *lmcA* was combined with a deletion of either *cmpL1* or *cmpL4*. Unlike deletion of *cmpS4*, which resulted in a severe growth defect when combined with a Δ*cmpL1* allele, the combined inactivation of LmcA with either *cmpL1* or *cmpL4* disruption did not result in a growth defect (**Fig. 3B**). Furthermore, deletion of *lmcA* alone or in combination with *cmpL1* or *cmpL4* did not result in a dramatic reduction in TMM or TDM accumulation like the Δ*cmpS4* Δ*cmpL1* or Δ*cmpL1* Δ*cmpL4* double mutants (**Fig. 3D**). We therefore conclude that LmcA is not required for mycolic acid transport via either of the CmpL transport pathways.

Although our genetic results implicate CmpS4 in mycolic acid transport by CmpL4, the prior results with LmcA suggest the possibility that CmpS4 may also function in LM/LAM synthesis. We therefore investigated the effect of CmpS4 on LM/LAM formation. Unlike Δ*lmcA* cells, those lacking CmpS4 did not display a truncated LM/LAM phenotype when these lipoglycans were extracted, separated on an SDS-PAGE gel, and visualized with ProQ Emerald staining (**Fig. 3C**). Thus, there appears to have been a functional diversification of CD36-family proteins in *Cglu* with LmcA acting in the LM/LAM synthesis pathway and CmpS4 promoting the activity of CmpL4 for mycolic acid transport similar to the role of PgfA in the MmpL3 mycobacterial transport pathway.

### CmpS4 interacts with CmpL4

Given the functional similarities between CmpS4 and PgfA, we suspected that CmpS4 might interact with the CmpL4 transporter to facilitate its activity. Indeed, AlphaFold2 (25) predicts a high-confidence complex between CmpS4 and CmpL4 (**Fig. 4A**). To validate this potential interaction, we coproduced an ALFA-tagged CmpL4 fusion (ALFA-CmpL4) together with a Halo-tagged fusion of CmpS4 (Halo-CmpS4) in *Cglu* and monitored copurification of the proteins following detergent-solubilization and capture of ALFA-CmpL4 on anti-ALFA resin. As predicted, Halo-CmpS4 was detected in the eluate from the anti-ALFA resin when it was coproduced with ALFA-CmpL4 but not in the eluate from extracts producing an untagged CmpL4 control (**Fig. 4B**). We also found that ALFA-CmpL4 was stable in cells independent of whether they were inactivated for CmpS4 (**Fig. 4C**). Similarly, ALFA-CmpS4 remained stable in the absence of CmpL4 (**Fig. 4C**). Importantly, we also demonstrated that ALFA-tagged CmpL1 does not copurify with Halo-CmpS4, indicating that CmpS4 acts specifically in the CmpL4 pathway (**Fig. S3**).

**Figure 4.**
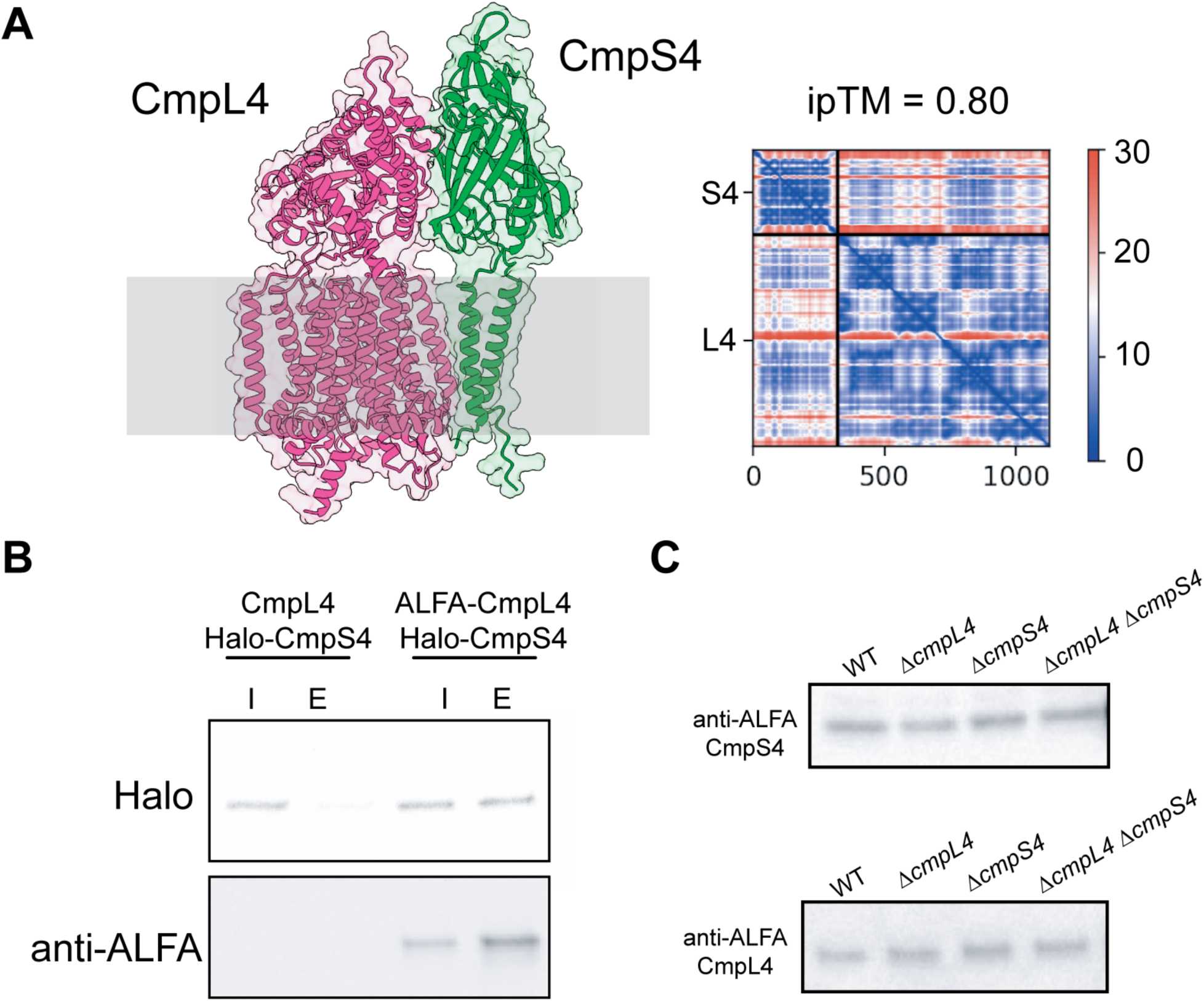
CmpL4 and CmpS4 form a complex. **(A)** AlphaFold2 predicted structure of a CmpL4-CmpS4 complex. Model shown has the highest predicted alignment error (PAE) among all predictions. PAE plot and ipTM value for the prediction are shown to the right. **(B)** Coimmunoprecipitation of ALFA-CmpL4 and Halo-CmpS4. Input and elution fractions are from anti-ALFA resin purifications of extracts prepared on cells producing untagged CmpL4 or ALFA-CmpL4 with Halo-tagged CmpS4 as indicated. To visualize Halo-CmpS4, input and elution fractions were treated with 10 nM Janelia Fluor 549 Halo ligand for 15 min at room temperature before denaturation, SDS-PAGE analysis, and fluorescence imaging of the gel. ALFA-tagged protein was detected via immunoblotting with anti-ALFA antibody. **(C)** Anti-ALFA immunoblots of extracts from the indicated genetic backgrounds producing either ALFA-CmpS4 (top) or ALFA-CmpL4 (bottom).

To investigate the importance of the predicted CmpS4-CmpL4 interaction for mycomembrane biogenesis via the CmpL4 pathway, CmpS4 variants with amino acid substitutions within the CmpS4-CmpL4 interface were generated and tested for function (**Fig. 5A and S4**). The poor growth of the Δ*cmpS4* Δ*cmpL1* double mutant made it difficult to reliably transform with different *cmpS4* expression constructs to assess complementation. We therefore took advantage of the compound AU1235, which has previously been shown to specifically inhibit CmpL1 and not CmpL4 (5, 6, 9). As expected, AU1235 treatment does not affect growth of wild-type cells due to the presence of a functional CmpL4 pathway. However, the compound causes a severe growth defect in cells inactivated for either CmpL4 or CmpS4 (**Fig. 5B**). An expression construct producing a Halo-CmpS4 (WT) fusion restored the growth of Δ*cmpS4* cells treated with AU1235 (**Fig. 5B**). The production of Halo-CmpS4 variants with a single substitution at residues P80, R118, or L136 [P80A, R118D, or L136A] retained function as indicated by their ability to promote growth of the Δ*cmpS4* mutant following AU1235 treatment (**Fig. S4**). By contrast, a Halo-CmpS4 variant harboring all three substitutions (CmpS4-mut3) poorly complemented the AU1235 sensitivity phenotype of Δ*cmpS4* cells (**Fig. S4**) and the observed complementation was even worse upon the addition of a fourth substitution Q106F (CmpS4-mut4) to the fusion (**Fig. 5B**). Notably, the Halo-CmpS4 fusions with the triple or quadruple substitutions accumulated to levels equivalent to those of the wild-type fusion (**Fig. S5**). Overall, our results indicate that CmpS4 forms a complex with CmpL4 and that the interaction interface predicted by AlphaFold is likely to be critical for the function of the CmpL4 mycomembrane assembly pathway.

**Figure 5.**
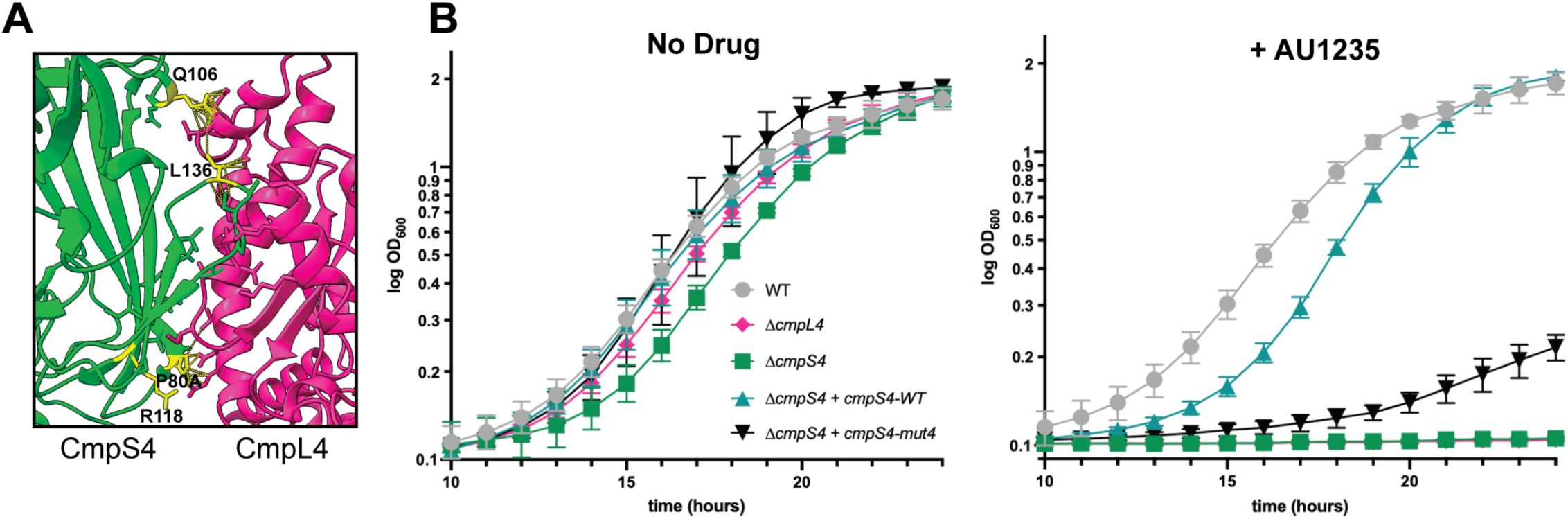
The CmpL4-CmpS4 interface is important for mycomembrane biogenesis. **(A)** Zoomed-in view of the CmpS4 (green)-CmpL4 (hot pink) interface highlighting CmpS4 residues P80A, Q106, R118, and L136 that were altered in the substitution variants tested for functionality. **(B)** Growth curves of the indicated strains in BHI medium with or without AU1235 treatment as indicated. Results for biological triplicates are shown.

### Phylogenetic distribution of PgfA, LmcA, and CmpS4

To investigate the conservation of CmpS4 and the related CD36-family proteins, we analyzed their phylogenetic distribution. The HMMER profile built from the CD36-like/DUF3068 Pfam domain (PF11271) was used to search proteomes of 50 species spanning the Actinomycetota, selected based on a previously published analysis on the origin of the mycomembrane (26). This dataset was supplemented with additional *Corynebacterium* species to increase representation of this genus. To sample the family more broadly for phylogenetic analysis, the search was repeated against UniProt reference proteomes. The resulting sequences, together with the proteins identified in the species-specific survey, were then used to generate a maximum-likelihood phylogeny rooted on the human CD36 as an outgroup (**Fig. S6**). The CmpS4-containing clade was composed entirely of corynebacterial sequences (UFBoot ≥ 99), whereas the LmcA-like proteins (UFBoot ≥ 99) were found in corynebacteria as well as the closely related *Lawsonella* and *Dietzia* genera. Every corynebacterial CD36-like protein fell into either one of these clades. By contrast, all mycobacterial proteins clustered with *Mtb* PgfA (**Fig. S6**). Because CmpS4-like proteins form a genus-wide clade found in no other group, and most species encode both CmpS4-and LmcA-like proteins, the tree supports a duplication early in the diversification of the corynebacteria. The deeper relationships among CmpS4, LmcA, and PgfA are weakly supported, so the order and timing of divergence cannot be resolved. The CmpS4 and LmcA clades show long branches, consistent with rapid sequence, and possibly functional, divergence after duplication, although this remains to be tested.

Analysis of a subset of the identified CD36 homologs among a diverse set of the Actinomycetota revealed that these proteins are commonly encoded within a locus that is syntenic with the *pgfA/lmcA* locus of *Mtb* and *Cglu* (**Fig. 6 and S7**). Like *Cglu*, several organisms encode additional CD36-like proteins beyond those located in the *pgfA/lmcA* locus with the corynebacterial CmpS4-like proteins being uniquely located in a conserved locus that includes the *rpoB* and *rpoC* genes (**Fig. 6 and S7**). Notably, CD36-like proteins are not restricted to bacteria that produce a mycomembrane, suggesting that they are likely playing roles in the transport of molecules other than mycolic acids. Overall, this analysis indicates that CD36-like proteins are widely distributed among the Actinomycetota and that the CmpS4 lineage is restricted to corynebacteria, consistent with the LmcA/CmpS4 functional diversification having occurred solely within this genus.

**Figure 6.**
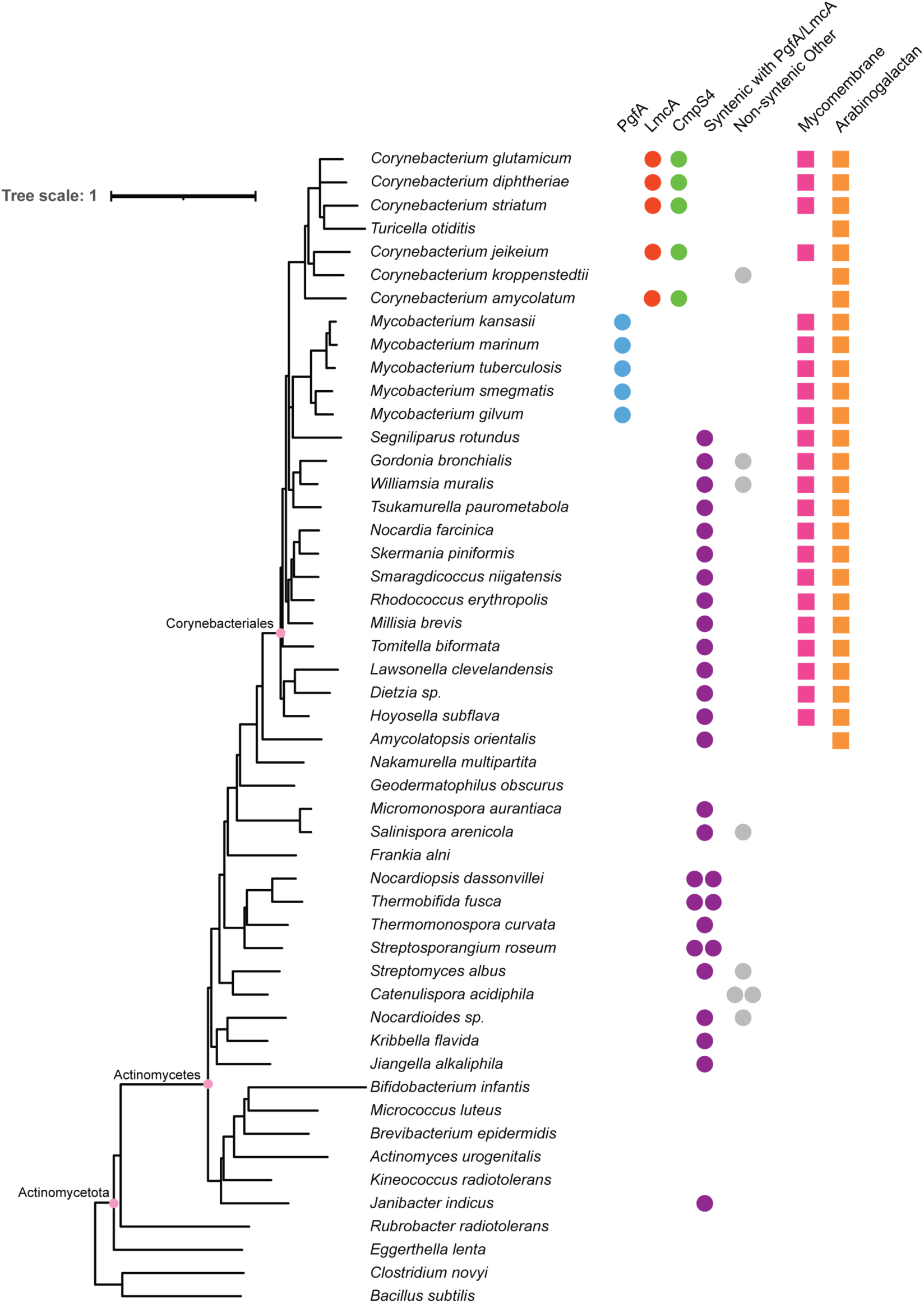
Phylogenetic distribution of CD36-like proteins. Presence/absence and classification of CD36-like proteins in 50 species spanning the Actinomycetota and 2 outgroups, on a species tree from the Genome Taxonomy Database (GTDB-Tk R232 v2.8.0) and pruned to the species shown. Scale bar indicates branch length as in the GTDB database tree. Circles indicate the presence of a single CD36-like protein, and the color of each circle indicates the classification of the protein(s) found in the proteome: PgfA (blue), LmcA (red), CmpS4 (green), syntenic with the *pgfA/lmcA* locus (purple), and other, non-syntenic (grey). Note that the latter two classes did not cluster with PgfA, LmcA, or CmpS4 in the phylogeny (**Fig. S6**). More than one circle in a row indicates more than one protein in that class is encoded in the genome. Squares indicate the presence of a mycomembrane (pink) and arabinogalactan (orange), as determined by a published phylogenetic analysis (26). Pink circles at nodes mark the Corynebacteriales, Actinomycetes, and Actinomycetota.

**Figure 7.**
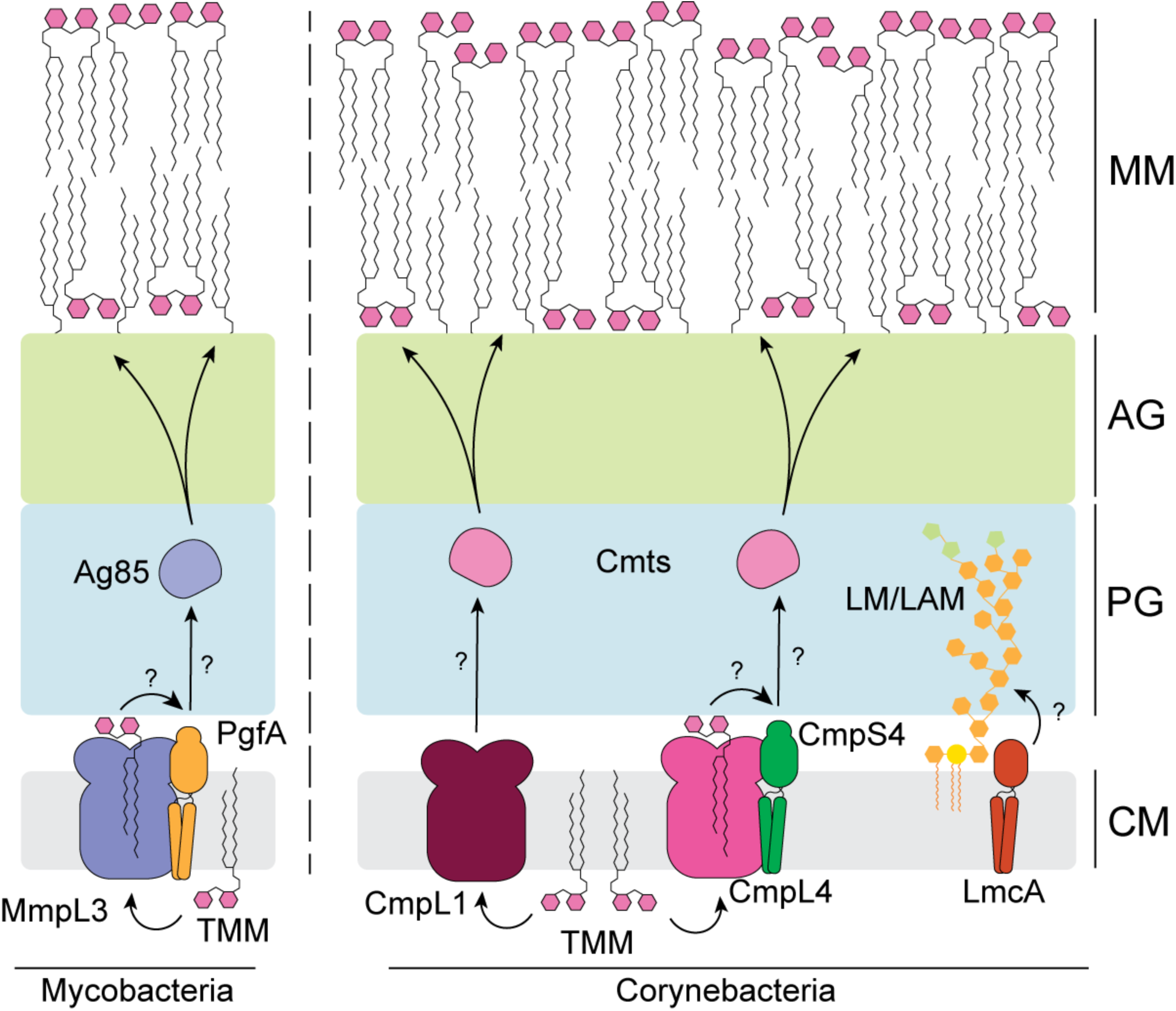
Comparison of CD36-like protein function in mycobacteria and corynebacteria. Schematic depicting mycomembrane biogenesis in mycobacteria and corynebacteria. Mycobacteria have a single CD36-like protein, PgfA, that partners with MmpL3 to promote TMM transport. Corynebacteria, on the other hand, encode two CD36-like proteins with distinct functions: CmpS4 that partners with the transporter CmpL4 for TMM transport and LmcA that functions in LM/LAM biogenesis. Whether CmpL1 also requires a partner to promote TMM transport remains unclear.

## DISCUSSION

Transporters in the RND family commonly function in the movement of substrate molecules across the cell envelope of bacteria (7, 27). In members of the Mycobacteriales, these factors are required for the transport of mycolic acids from the inner membrane where they are made to the cell surface for the formation of the mycomembrane. MmpL3 is the essential mycolate transporter in mycobacteria (5, 8, 9). It was recently found to form a complex with the CD36-family protein PgfA (13). Like MmpL3, PgfA is essential in mycobacteria and has been implicated in mycolate transport. Whether the related mycolate transporters of corynebacteria, CmpL1 and/or CmpL4, similarly function in conjunction with a CD36-family protein has remained unclear. Much of the confusion in this regard stems from the finding that the corynebacterial CD36-family protein LmcA, which is encoded in the analogous genomic position as PgfA in mycobacteria, is required for LM/LAM biogenesis (20). PgfA was not found to have a similar role in LM/LAM synthesis in mycobacteria (13). Thus, it appeared possible that the mechanism of mycolic acid transport might differ between corynebacteria and mycobacteria with the CmpL transporters potentially functioning without a CD36-family partner. Here, we show that *Cglu* encodes a second CD36-family protein, CmpS4. Despite being encoded at a genetic locus that is not syntenic with mycobacterial *pgfA*, CmpS4 is the functional analog of PgfA. It partners with CmpL4 to promote mycomembrane biogenesis. Thus, the mechanisms of mycolic acid transport by MmpL3-PgfA and CmpL4-CmpS4 are likely to be similar.

How CmpS4/PgfA functions in mycolic acid transport remains to be determined. Given the positioning of CmpS4 within the predicted structure of the CmpS4-CmpL4 complex and the finding that PgfA binds mycolic acids, a model in which CmpL4 transfers TMM to CmpS4 as an intermediate step in the transport process is plausible. Further work will be required to test this possibility and to investigate whether CmpS4/PgfA facilitate the transfer of mycolates from their cognate transporters to the MTases directly or via an intermediary.

The role of LmcA in LM/LAM biosynthesis also requires further study as does its evolutionary origin. Although our phylogenetic analysis suggests a gene duplication event within the corynebacteria likely gave rise to LmcA and CmpS4, the details of their functional diversification remain unclear. Does LmcA have a transport function related to PgfA/CmpS4 but for LM/LAM lipoglycans instead of mycolic acids? Or has it diverged from an ancestral PfgA factor to acquire a new function in LM/LAM polymerization? Given the effect of LmcA inactivation on LM/LAM polymer length, we favor this latter possibility, but other potential functions warrant investigation. In addition to the LmcA/CmpS4 functional divide, it will also be interesting to determine whether CD36-like proteins in other members of the Actinomycetota have functions that mirror those of the mycobacterial and corynebacterial proteins or if they participate in processes distinct from lipid transport and/or glycan polymerization.

In conclusion, we have identified a new CD36-family protein that functions with CmpL4 in *Cglu* to promote mycolic acid transport. This finding indicates that there has been a functional diversification of CD36-family proteins in corynebacteria with CmpS4 promoting mycomembrane biogenesis and LmcA acting in the LM/LAM synthesis pathway. Because CmpL4 functions with a CD36-family protein analogous to the MmpL3 partner PgfA, our results along with those of a related paper on the CmpL4 pathway (23) indicate that CmpL4 is the functional corynebacterial equivalent of MmpL3 even though CmpL1 shares greater sequence relatedness with MmpL3 and is targeted by the same inhibitors. Whether CmpL1 also requires partner proteins for its activity remains an outstanding question that we are currently investigating using a similar genetic approach to that described here for CmpL4. Continued investigation into the function of the *Cglu* transporters and comparing their transport activities with that of MmpL3 and other RND lipid transporters used by Mycobacteriales bacteria holds great promise for elucidating the mechanism of mycomembrane biogenesis and the development of new inhibitors of the process for therapeutic use.

## MATERIALS AND METHODS

### Bacterial strains and growth

All *Cglu* strains used are derivatives of MB001 (28). Strains were grown at 30°C in Brain Heart Infusion (BHI) medium (BD cat# BD211059) or BHI supplemented with 9.1% sorbitol (BHIS). Theophylline was used to induce ectopic expression of genes integrated at the *attB* site under control of the *riboE* riboswitch (29, 30). Isopropyl-beta-D-1-thiogalactopyranoside (IPTG) was used for induction of genes under P*_tac_* promoter control in pTIGR5-derived multicopy plasmids (31, 32). Kanamycin (Kan, 15 µg/ml) and chloramphenicol (Cam, 3.5 µg/ml) were used for antibiotic selection. *E. coli* strains DH5alpha (NEB) and NEB-10beta (NEB) strains were used for the cloning of all plasmids. Strains were grown at 37°C in LB (1% tryptone, 0.5% yeast extract, and 0.5% NaCl). For antibiotic selections, Kan and Cam were both used at 25 µg/ml. Strain, plasmids, primers, and geneblocks used in this study are listed in **Tables S1-S4**.

### Preparation of electrocompetent Cglu

Overnight cultures were subcultured 1:100 in BHIS supplemented with 2.5% glycine and 0.1% Tween80 and grown at 30°C until they reached OD_600_ ∼0.3 (about 3 hours). Cells were pelleted (10 min, 3000 rcf, 4°C), washed twice with chilled 10% glycerol, and aliquoted into 100 µL samples, and frozen at −80°C.

### Transposon mutagenesis

*Cglu* strains MB001 [WT] and a Δ*cmpL1* derivative were transformed with the vector pHCL137 encoding the transposon conferring kanamycin resistance, an apramycin resistance gene, and the Himar C9 transposase gene under the control of a RiboE1 riboswitch. The plasmid also harbors a temperature-sensitive replicon from pCGR2 (33) that is functional at 25°C. For each library, 200-400 ng of plasmid was electroporated at 1.8 kV, 25 µF, and 200 Ω in a 1mm cuvette. Cells were then resuspended in 900 µL BHIS, heat-shocked at 46°C for 6 min (34), and recovered at 25°C for at 3 hours. Cells were subsequently plated onto BHIS-Agar supplemented with apramycin (12.5 µg/mL) and incubated for 2-3 days at 25°C. The resulting transformants were scrapped from the plate, pooled, and resuspended in 50 mL of BHIS supplemented with kanamycin (15 µg/mL) and theophylline (0.5 mM) to induce transposition. The resulting suspension was incubated overnight at 25 °C with shaking at 220rpm. The culture was then adjusted to an OD_600_ of 2.0 and a final glycerol concentration of 24%, and aliquots of the transposon mutagenized strains were frozen at −80°C.

To assess transposition efficiency, a thawed aliquots of the pHCL137 transformants were serially diluted and plated on BHIS with or without kanamycin at 30°C, the non-permissive temperature for plasmid replication. Transposition frequency was then calculated as the number of colony forming units (CFUs) on the kanamycin plates divided by the CFUs on the plates without drug. Additionally, 100 kanamycin-resistant colonies were patched on BHIS plates with apramycin to check for the retention of the transposon delivery plasmid. If the transposition frequency was ≥0.01% and the frequency of apramycin resistance was below 2%, the frozen mutagenized cells were deemed acceptable for transposon library preparation.

To prepare transposon mutagenized libraries, aliquots of the mutagenized cells were thawed and plated on twenty large BHIS-Kan agar plates (150x15 mm) with a target of approximately 50,000 CFUs per plate. After overnight incubation at 30°C, colonies were scraped, pooled, and resuspended in 25 mL of BHIS.

### Transposon sequencing analysis

An aliquot of the transposon library containing an equivalent number of cells to that of a 1 mL culture at OD_600_ = 5.0 was pelleted. The cells were then resuspended in 540 µL of 50 mM EDTA supplemented with 60 µL of 10 mg/mL lysozyme and incubated at 37 °C for 30 min to 1 hour. Purification of genomic DNA (gDNA) was then performed using the Promega Wizard Genomic DNA Purification Kit according to the manufacturer’s recommended protocol. Purified gDNA was stored at 4°C overnight. To shear the DNA, 4 µg was transferred into low-adhesion tubes and subjected to sonication with a Bioruptor (HIGH, 10 cycles of 30 sec ON/90 sec OFF). Fragmentation was assessed by agarose gel electrophoresis with the goal of obtaining a size range < 600bp and centered around 300-400bp. Following fragmentation, the gDNA was further purified using Agencourt AMPure XP beads per the manufacturer’s recommended protocol and resuspended in 32 µL of dH_2_O.

A 3’-poly-dC tail was added to the end of the sheared gDNA as previously described (35, 36). Briefly, a mixture of dCTP and ddCTP was added to the gDNA fragments along with terminal deoxynucleotidyl transferase (37°C, 1 hour; 75°C, 20min). The products were then purified with Performa^®^ DTR Gel Filtration Cartridges (Edge Biosystems, Cat. No. 42453). The tailed gDNA fragments were then amplified using a two-staged nested PCR. Nested PCR 1 was performed using 25 µL of Platinum SuperFi II PCR Master Mix (Thermo Fisher Scientific, Cat. No 1236010), 10 µL 3’-poly-dC DNA, 2 µL PolyG-1^st^-1 primer (30 µM), and 1 µL Cg-TnSeqForward1 primer (30 µM) with the final volume adjusted to 50µL. Reaction conditions were: 1X 95°C 1min, 25X [95°C 30 sec, 60°C 30 sec,72°C 2min], 1X 72°C 2min. Nested PCR 2 was performed using the same master mix, 5 µL Nested PCR 1 reaction, 1 µL Cg-TnSeqForward2 primer (30 µM) and, 1 µL of Illumina barcode primer (KIT Illumina TruSeq Small RNA) with the final volume adjusted to 50µL. Reaction conditions were: 1X 95°C 1min, 15X [95°C 30 sec, 60°C 30 sec, 72°C 2min], 1X 72°C 2min. The products of the second reaction were quantified using the Qubit High Sensitivity DNA Kit, and libraries were pooled to equivalent concentrations based on Qubit readings. The quality of pooled and individual libraries was assessed on a 2% agarose gel (130V, 50 min). Gel fragments (250-500 bp) were excised and purified using a Qiagen gel extraction kit following the manufacturer’s protocol, with slight modifications: the DNA slab was incubated in QG buffer at 37 °C for 1 hour; isopropanol was added at half the standard QG buffer volume, followed by an additional QG buffer wash; elution was performed using pre-warmed HPLC-grade water. Purified library DNA was sequenced with a MiSeq sequencer (M03776) according to Illumina protocols, using a custom sequencing primer (Himar1seq). PhiX was added at a 1:9 ratio relative to the library DNA.

Reads were mapped to the *Corynebacterium glutamicum* MB001 genome (NCBI accession CP005959) with bowtie2 (v.2.5.4) (37), using local alignment mode to account for partial transposon and adapter sequences. Mapped reads were sorted and filtered to have a mapping quality score of at least 40 prior to determining read depth per base pair for the forward and reverse strands with SAMtools (v.1.22.1) (38). Custom R scripts then converted these data to transposon insertion counts per integration site by quantifying changes in read depth. Only reads mapping to TA sites were considered for downstream analyses. Differential transposon insertion density was assessed for each gene with at least nine TA sites with nonzero read count in either library using a Gamma-Poisson Generalized Linear Model as implemented in the glmGamPoi package (39) (v.1.18.0) in R (v.4.4.1), and data were considered paired across TA sites between the two libraries in the model design. Size factors were calculated as the summed read count per library divided by the mean of these sums, to account for library size bias. Whenever normalized read counts are displayed, this refers to the raw read counts divided by their library-specific size factor. P-values were adjusted with the Benjamini-Hochberg procedure, and the significance cutoff alpha was set at 0.1. Raw sequencing data will be deposited on the NCBI Sequence Read Archive upon manuscript submission, and the corresponding project accession number will be reported here.

### Recombineering

Recombineering was performed as previously described (32). Briefly, the Kan^R^ cassette from pEWL74 was PCR-amplified with 50 bp flanking homology to the desired locus. Cre recombinase from pEWL89 was used to remove the resistance cassette, leaving behind *lox*66 and *lox*72 scars.

### Plasmid construction

All plasmids were generated with isothermal assembly (ITA). ITA reactions were either transformed directly into chemically competent DH5alpha by heat shock (42°C, 45 sec) or purified before being electroporated into electrocompetent NEB-10Beta cells (10 µL of cells was resuspended in 190 µL 10% glycerol). Electroporations were done with a Micropulser electroporator (Bio-Rad) at 2.0 kV in 2 mm electroporation cuvettes (MedSupply Partners).

#### Viability assays

Overnight cultures were diluted to a OD_600_ of 0.5 in 1 mL of BHIS. Samples were then pelleted (5 min, 5000 rcf) and resuspended in 200 µL BHIS. Serial dilutions of the concentrated resuspension were prepared in BHIS, and an aliquot of each dilution (5 µl) was then spotted on BHIS agar plates. Spots were allowed to dry before incubating the plates at 30°C for growth for 18-20 hrs.

### AU1235 susceptibility assay

Overnight cultures were subcultured 1:50000 in BHI supplemented with DMSO vehicle control or 25 µM AU1235 (MedChem Express) in a 96-well plate (Corning). Cells were then grown at 30°C with shaking in a Tecan Spark. OD_600_ measurements were recorded every 2 minutes for 24 hrs.

### 6-TMR-Tre Incorporation

Overnight cultures were subcultured 1:100 in BHIS and grown until they reached OD_600_ of 0.3. Cells were then resuspended in BHIS supplemented with 100 µM 6-TAMRA-Tre (Tocris) before incubation at 25°C for 30 min. Samples were pelleted, washed twice with 1X PBS (pH 7.4), and resuspended in 1X PBS (pH 7.4). Cells (200 µl) were then placed in black-walled 96-well plates before their fluorescence (580 nm emission, 532 nm excitation) was measured in a Tecan Infinite M. Plex.

#### Co-immunoprecipitation

Overnight cultures were subcultured in 1:100 500 mL BHI supplemented with 5 µM IPTG (to induce expression of ALFA-CmpL1 or ALFA-CmpL4 under P*_tac_* control) and 125 µM theophylline (for induced expression of Halo-CmpS4 under P*_sod_*-*riboE1* control). Subcultures were grown until they reached an OD_600_ of ∼1.0 – 1.5 before they were pelleted (15 min, 4000 rpm, 4C). Pellets were resuspended in 30 mL lysis buffer [1X PBS (pH 7.4), 2 mg/mL lysozyme, 1X protein inhibitor cocktail (Roche), and 112 U of Pierce Universal Nuclease (ThermoFisher Scientific)]. Resuspensions were incubated at 37°C for 30 minutes before being passed through an EmulsiFlex-C3 cell disruptor (Avestin) 5-7 times at 15K −20K psi to lyse cells. Cell debris was removed from lysates via centrifugation (10 min, 10000 rcf, 4°C), and then lysates were ultracentrifuged (45 min, 35K rpm) for collection of the membrane fraction.

Membrane fractions were homogenized with 3 mL membrane extraction buffer (1X PBS, pH 7.4, 1% DDM) and a Dounce homogenizer (Wheaton), then tumbled head-over-tail at 4°C for one hour. To remove additional debris from membrane extractions, samples were centrifuged (15 min, 10000 rcf, 4C) and their supernatants were incubated with 40 µL packed volume of pre-equilibrated ALFA resin (NanoTag Biotechnologies) for one hour at 4°C with head-over-tail tumbling. Resin was collected from samples via quick centrifugation and washed four times for 5 min each at 4°C with a gradient of DDM (0.5% DDM, 0.25% DDM, 0.125% DDM, and 0.0625% DDM, all in 1X PBS, pH 7.4 and 133 mM NaCl). To elute proteins, the resin was incubated for 15 minutes in elution buffer (1X PBS, pH 7.4, 0.05% DDM, 133 mM NaCl, 200 µM ALFA peptide) at room temperature.

### Immunobloting and Halo-tag detection

Protein elutions from the NanoTag resin were treated with 10 nM of 549 HaloTag ligand (Janelia) and incubated for 15 min at room temperature. Samples were denatured with incubation in reducing 1X Laemmli buffer (3% SDS, Boston Bioproducts) for 15 min at room temperature. Denatured samples were loaded into a 4-20% TGX gel before being run in SDS-PAGE running buffer (3.03% Tris base, 14.4% glycine, and 1.0% SDS) at 200V until samples reached the end of the gel (about 30 min). After SDS-PAGE separation, the 4-20% TGX gel was imaged on a Biorad ChemiDoc™ MP imaging system using the Cy3 filter to detect the Halo ligand. For detection of ALFA-tagged proteins, the gel was blotted to a PVDF membrane via Trans-blot Turbo transfer system (Bio-Rad). The membrane was blocked with 5% milk in PBST (1X PBS, pH 7.4 + 0.1% Tween20) for 1.5 hours and then incubated overnight at 4°C in ALFA nanobody-HRP conjugate (Cedarlane labs) diluted 1:5000 in 1% milk in PBST. The membrane was subjected to four washes of PBST, 10 min each, at room temperature. Finally, reagents from the Pierce ECL Western blotting substrate kit (Thermo Scientific) were added to the membrane to visualize protein bands via chemiluminescence. Chemiluminescence signal from the membrane was measured in a Transilluminator (Bio-Rad).

### Lipid profiling

Overnight cultures were subcultured to an OD_600_ of 0.05 and grown at 30°C until they reached an OD_600_ ∼1.0 (about 6 hours). Cells were pelleted in microcentrifuge tubes (5 min, 5000 rcf) and washed with 1X PBS, pH 7.4 three times. Pellets were resuspended in 1X PBS and transferred to glass conical tubes for lipid extractions. After pelleting (5 min, 10000 rcf), cells were resuspended in 1 mL of varying ratios of chloroform: methanol and incubated for 2 hrs each (first 1:2 chloroform:methanol, then 1:1 chloroform:methanol, and finally 2:1 chloroform:methanol). The organic fractions were collected following centrifugation (10 min, 10000 rcf) and pooled. Pooled fractions were dried via Rotary evaporator. Samples were then treated with 1 mL of 1:1 chloroform:water, vigorously vortexed, and centrifuged (10 min, 10000 rcf). The organic layer was removed, dried with Nitrogen, and then finally resuspended in 500 µL 1:2 chloroform:methanol. Lipid extract samples were analyzed by liquid chromatography high resolution mass spectrometry using a Vanquish – Orbitrap Exploris 240 system (Thermo Electron, Madison, WI). Samples were injected (5 μL) into an Acquity Premier HSS T3 1.8 μm, C18 column (2.1x100mm), with guard, using 6:4 acetonitrile:water with 10 mM ammonium formate and 0.1% formic acid (A) and 9:1 isopropyl alcohol:acetonitrile with 10 mM ammonium formate and 0.1% formic acid (B) at 0.3 ml/min and 45°C. Analytes were separated using a gradient from 30 to 98% B over 10 minutes, followed by a 98% B wash and equilibration to 30% B. Integrations were calculated using Thermo Xcalibur 4.5.445.18 Quan Browser.

### LM/LAM analysis

Overnight cultures were normalized to an OD_600_ of 1.0 before treatment with 2 mg/mL lysozyme and 50 ug/mL proteinase K for lysate preparation. Lysates were then boiled in 1X Laemmli buffer, separated via SDS-PAGE, and LM/LAM visualized with a ProQ Emerald staining kit.

### Phylogenetic analysis

A custom searchable dataset was created using a subset of 48 Actinobacteria and 2 bacterial outgroup species (*B. subtilis* and *C. novyi*) chosen from a prior analysis investigating the evolutionary origin of the mycobacterial envelope layers (26) along with added members of the *Corynebacterium* genus. Proteomes were downloaded from the NCBI database and combined into a single file. CD36-like (DUF3068) proteins were identified using a Hidden Markov Model (HMM) profile built from the Pfam domain family PF11271 (40). For the species survey the resulting HMMER profile was used with hmmsearch (HMMER v3.4) (41) to search the downloaded proteomes. The sequences were retrieved from the database and are reported in **Table S5**. The homologs were then matched back to the organism to which they belonged.

Each protein was assigned to one of five classes depending on sequence and genomic context. For each species, the genomic region surrounding each CD36-like gene was retrieved from NCBI as GenBank records using Entrez Direct efetch, with the start and stop coordinates at the edges of the syntenic loci chosen manually. The resulting loci were compared and visualized with clinker (v0.0.32) (42) at the default minimum identity 0.3. The resulting output groups homologous genes by pairwise sequence alignment and colors by group. Proteins encoded in the *pgfA/lmcA* locus, flanked by mycomembrane-implicated genes (*aftD, tmaT, mtrP*), were scored as syntenic with PgfA/LmcA, and proteins encoded elsewhere in the genome were labelled as non-syntenic. CmpS4-like proteins were identified by their location elsewhere in the genome in a locus containing *rplJ, rplL, rpoB,* and *rpoC*.

To place these proteins in a broader context and trace evolutionary relationships, the same profile was used with the HMMER web server (43) to search UniProt Reference Proteomes. Eukaryotic and archaeal hits were removed, apart from one eukaryotic sequence (*H. sapiens* CD36) retained as an outgroup during preliminary analyses. The remaining sequences were clustered at 95% identity using CD-HIT (v4.8.1, -c 0.95 -n 5 -aS 0.8) (44). Taxonomy was assigned to each sequence from UniProt and NCBI Taxonomy records, and sequences with no matching taxonomy record were removed. The sequences identified in the species survey (51 proteins) were added to the set so that every protein classified in the original analysis was represented. Where a protein had more than one domain hit, only the longest was kept, and domain sequences shorter than 150 amino acids were excluded. Human CD36 (UniProt P16671, residues 247-400, corresponding to the region matching the HMMER profile) was added as an outgroup.

Sequences were aligned with MAFFT (v7.526) (45) using the L-INS-I strategy (--localpair – maxiterate 1000), and poorly aligned columns were removed with ClipKIT (v2.14.0; -m gappy, 70% gap threshold) (46). The resulting alignment contained 878 sequences and 317 columns. Maximum likelihood trees were inferred with IQ-TREE (v3.1.2) (47) using the best-fit model selected by ModelFinder (v3.1.4) (48) with 1,000 ultrafast bootstrap replicates and 1,000 SH-aLRT replicates. The tree was rooted on the human CD36 protein as an outgroup. Branch support values are ultrafast boostrap values from the consensus tree. The tree was visualized and annotated using iTOL (v7) (49).

## ACKNOWLEDGEMENTS

The authors would like to thank members of the Bernhardt, Walker, and Rudner labs for excellent advice and many helpful discussions. Special thanks to Shailab Shrestha for advice on the phylogenetic analysis and Mike James at the Analytical Chemistry Core at Harvard Medical School where the lipid analysis was performed. This work was supported by Investigator funds from the Howard Hughes Medical Institute (to T.G.B).

## Supplementary Material for

**Figure S1.**
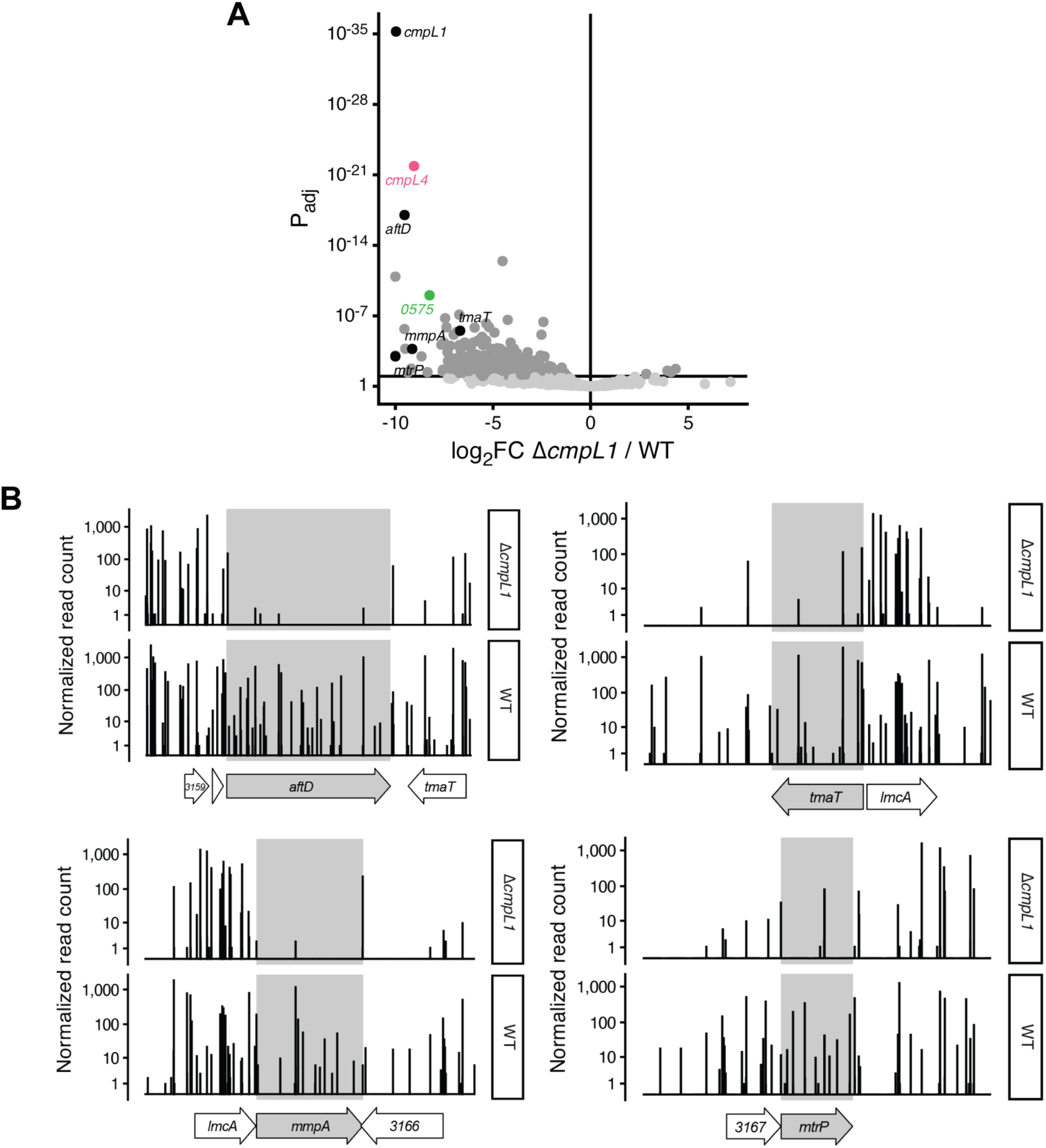
Tn-Seq results for other genes implicated in the CmpL4 pathway. **(A)** Volcano plot summary of the Tn-Seq results. Each gene is represented as a dot plotted according to the fold change (FC) in the frequency of transposon reads mapped to the gene in the Δ*cmpL1* strain versus wild-type and the statistical significance of this change (adjusted P-value, P_adj_). Genes of interest are highlighted for reference. **(B)** Profiles of transposon insertions in the indicated genetic loci for transposon libraries prepared in WT and Δ*cmpL1* cells.

**Figure S2.**
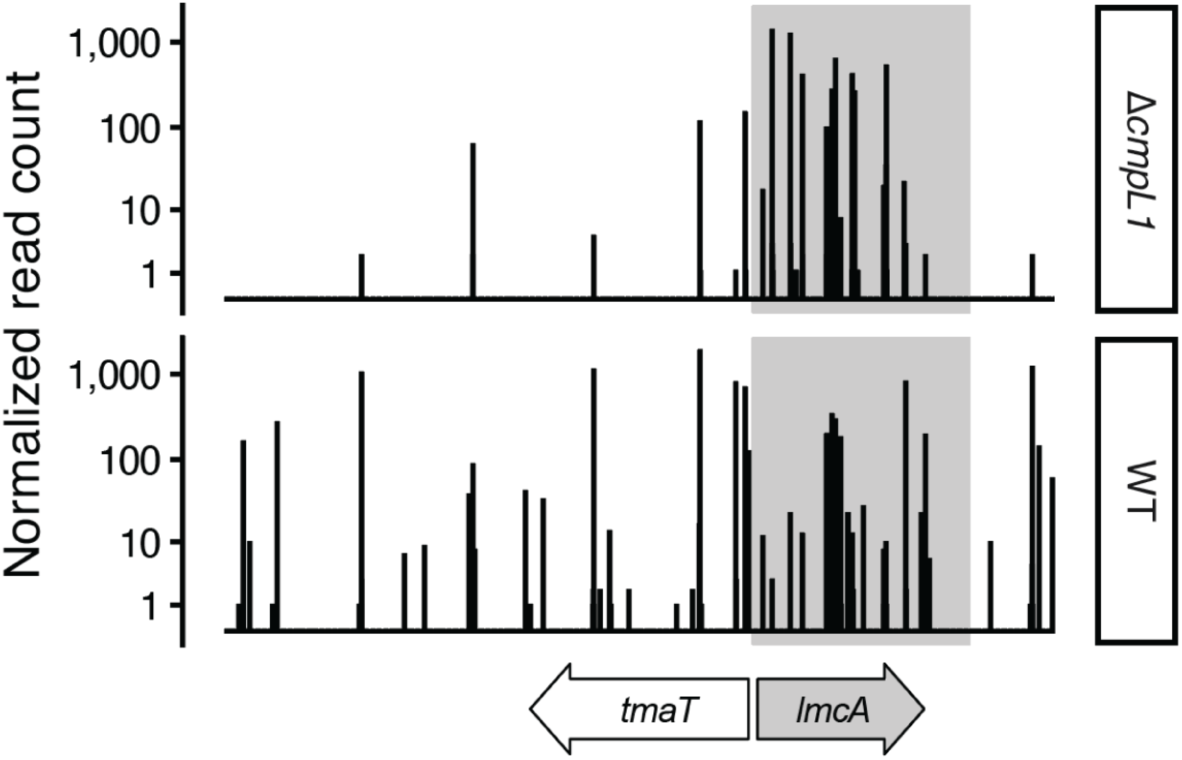
LmcA is not in the CmpL4 pathway. Profiles of transposon insertions in the *lmcA* locus for transposon libraries prepared in WT and Δ*cmpL1* cells.

**Figure S3.**
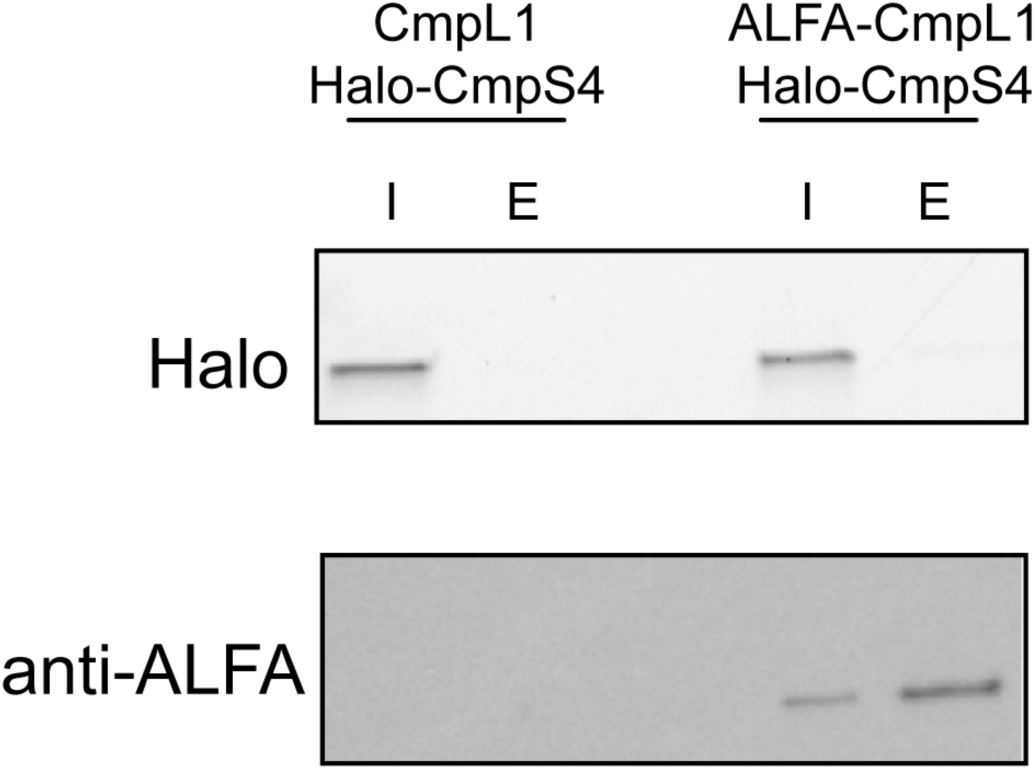
CmpS4 does not interact with CmpL1. ALFA-CmpL1 was immunoprecipitated in cells producing Halo-CmpS4. Input and elution fractions are from anti-ALFA resin purifications of extracts prepared on cells producing untagged CmpL1 or ALFA-CmpL1 with Halo-tagged CmpS4 as indicated. To visualize Halo-CmpS4, input (I) and elution (E) fractions were treated with 10 nM Janelia Fluor 549 Halo ligand for 15 min at room temperature before denaturation, SDS-PAGE analysis, and fluorescence imaging of the gel. ALFA-tagged protein was detected via immunoblotting with anti-ALFA antibody.

**Figure S4.**
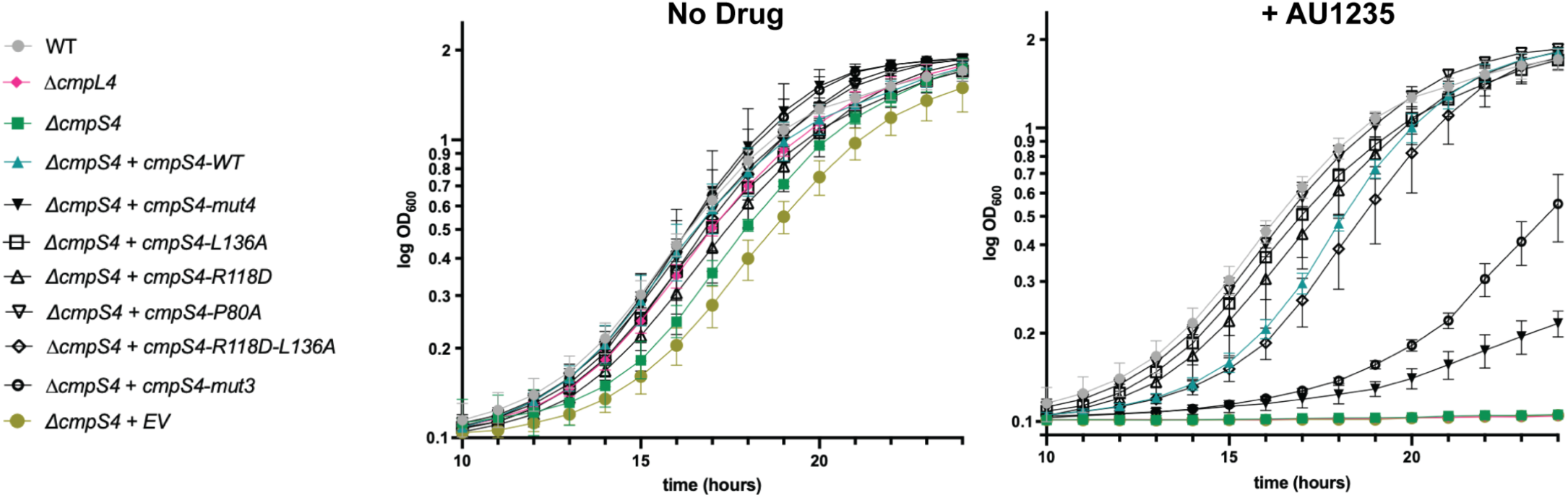
Testing additional variants with changes at the CmpL4-CmpS4 interface. Growth curves of the indicated strains in BHI medium with or without AU1235 treatment as indicated. Results for biological triplicates are shown. Note, the CmpS4 variants were expressed as Halo fusion proteins.

**Figure S5.**
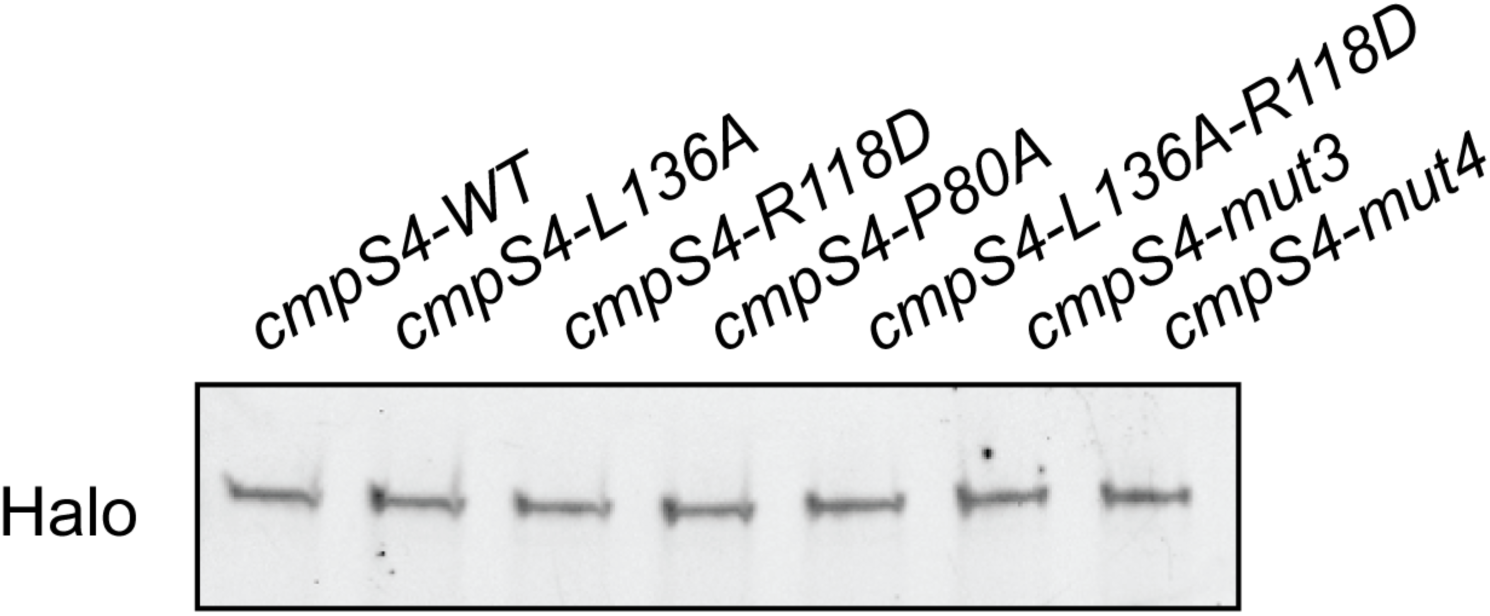
CmpS4 variants with changes at the CmpL4-CmpS4 interface are stable. Halo-CmpS4 variants were expressed in Δ*cmpS4* cells and the fusion proteins were detected following SDS-PAGE analysis using Janelia Fluor 549 Halo ligand as for the immunoprecipitation experiments.

**Figure S6.**
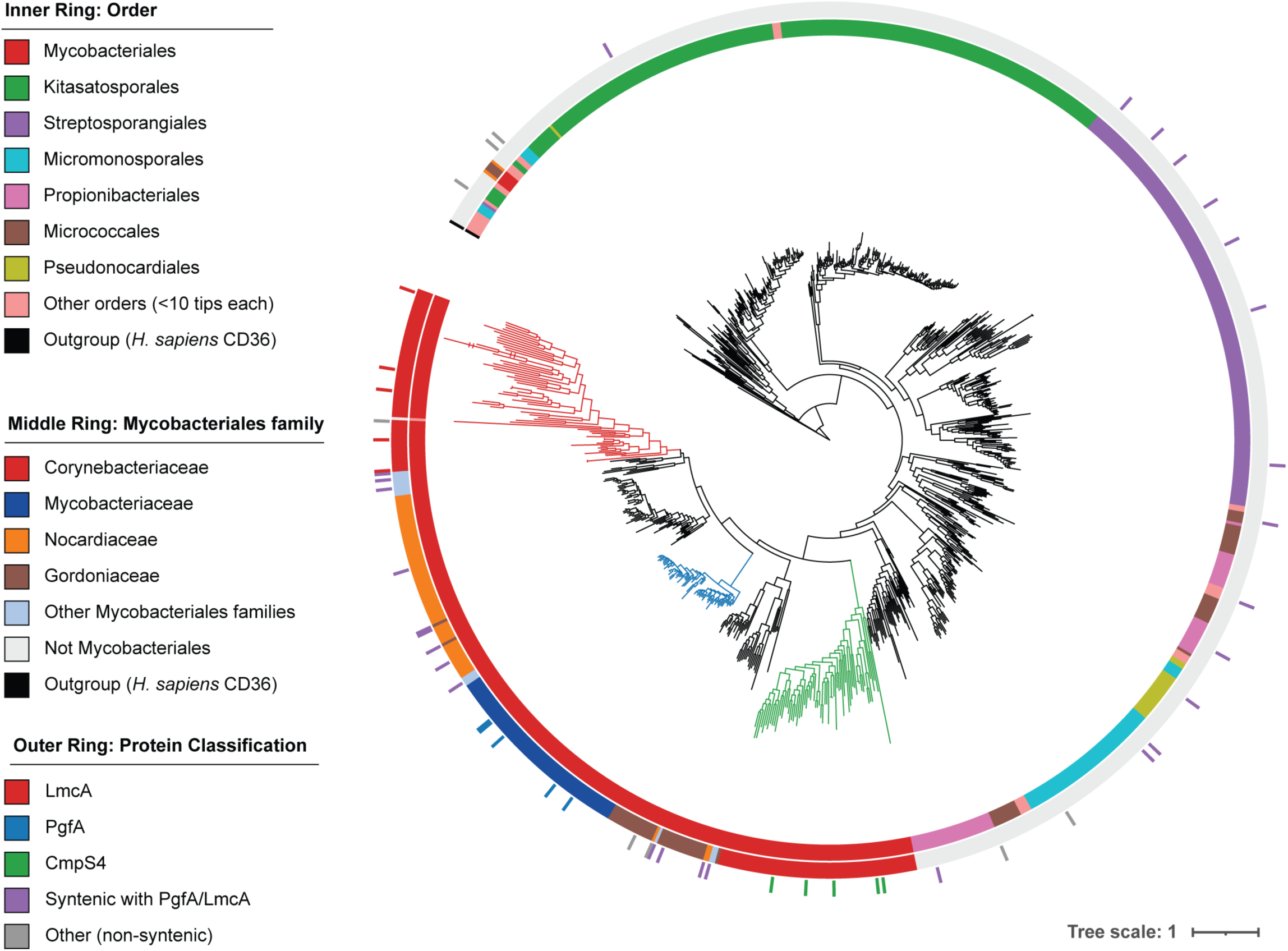
Phylogeny of CD36-like proteins. Maximum-likelihood phylogeny of 877 CD36-like domain sequences, rooted on human CD36. Branches are colored for the clades containing *Mtb* PgfA (blue), *Cglu* LmcA (red), and *Cglu* CmpS4 (green). CmpS4 and LmcA each form a clade containing corynebacterial proteins, and all mycobacterial proteins group with PgfA. Rings, from the inside: taxonomic order; family within the Mycobacteriales; and classification of the proteins identified in the survey of 50 species. Tree scale, substitutions per site. Ultrafast boostrap values for the PgfA, LmcA, and CmpS4 clades were: 100, 98.9, and 100

**Figure S7.**
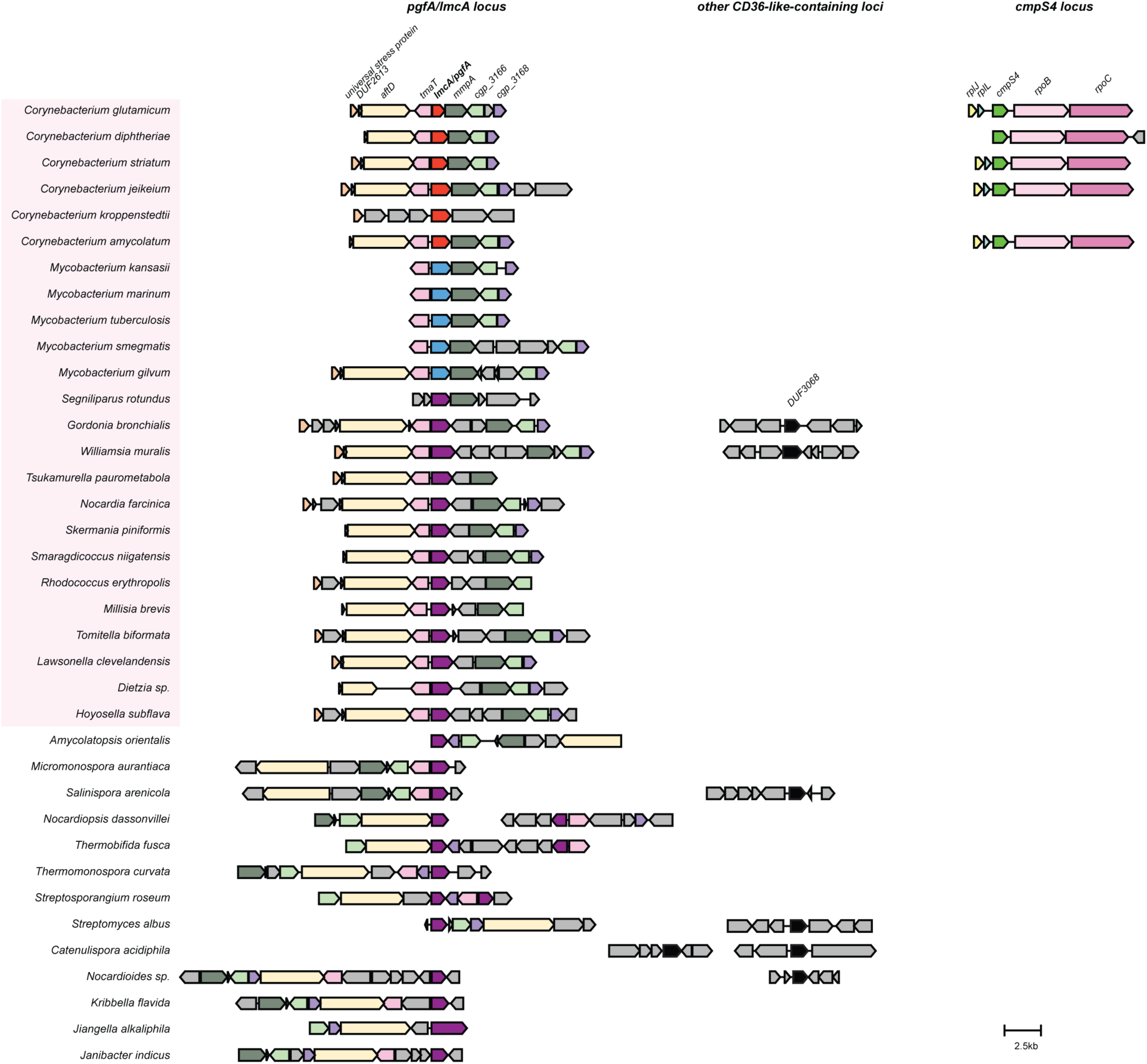
Survey of loci encoding CD36-like proteins. Genomic organization of the loci containing CD36-like genes. The *pgfA/lmcA* locus (left) is conserved across much of the phylum and carries *pgfA* in mycobacteria and *lmcA* in corynebacteria (in bold). Additional CD36-like genes outside this locus are shown in the middle (labelled DUF3068, in black). In corynebacteria, *cmpS4* is encoded in a separate locus (right). Genes are colored by homology. Scale bar, 2.5 kb. Species are in the same order as in (Fig. 6), and shaded species harbor a mycomembrane.

**Table S1.**
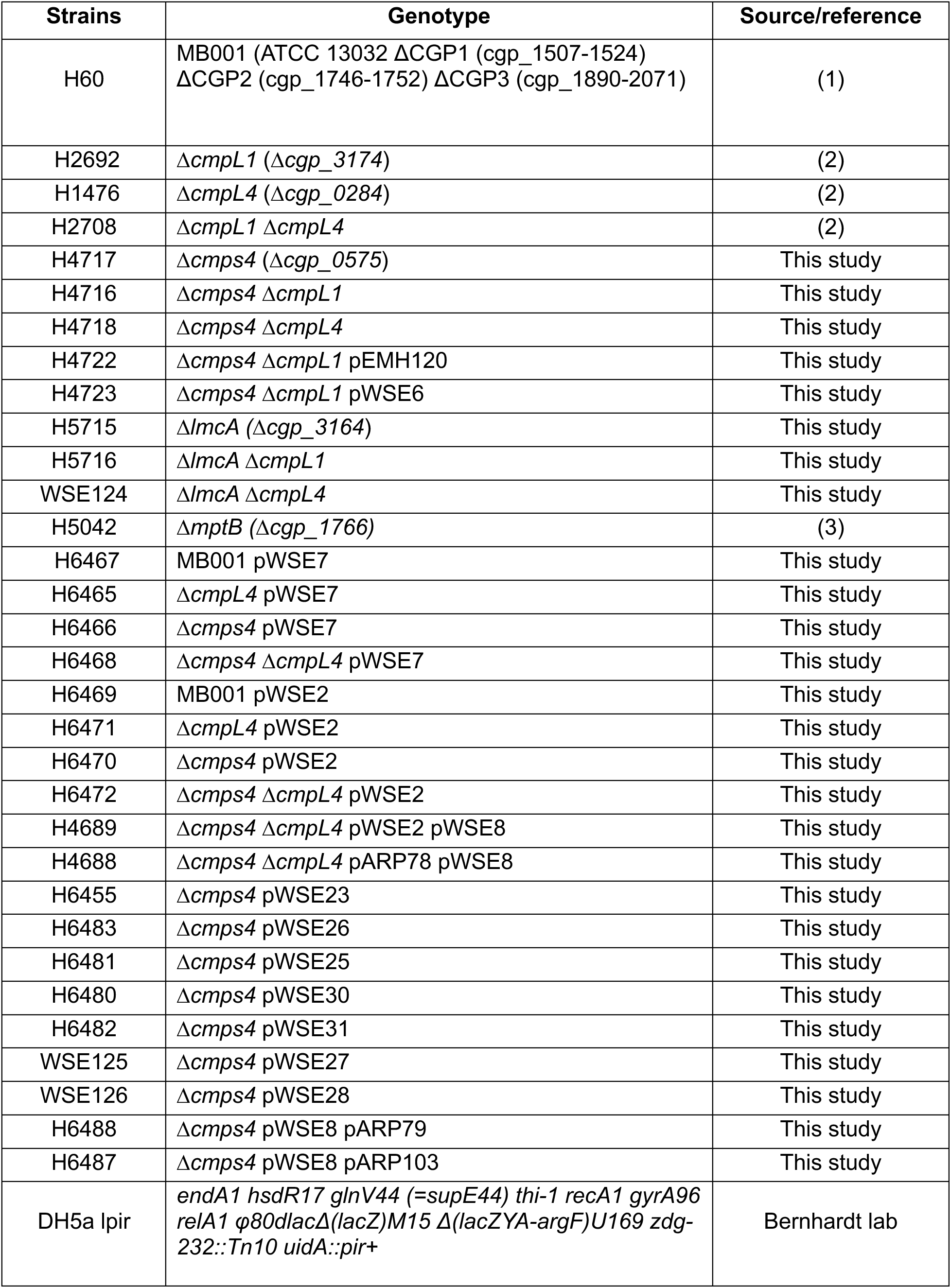
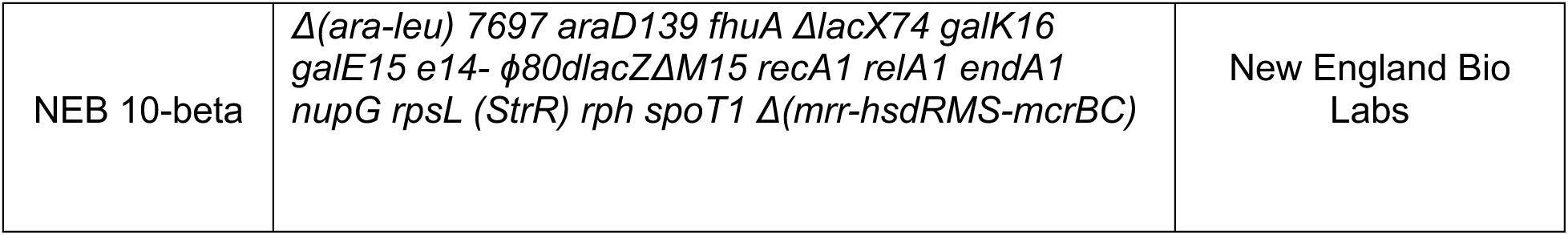
Strains used in this study.

**Table S2.** Plasmids used in this study.

| **Plasmid** | **Genotype** | **Source/reference** |
|---|---|---|
| pEMH120 | Ptac empty vector (CamR, pGA1 mini replicon) | (2) |
| pWSE6 | pEMH120::*cmps4* | This study |
| pWSE7 | pEMH120::*NtALFA-cmps4* | This study |
| pWSE2 | pEMH120::*NtALFA-cmpL4* | This study |
| pARP100 | Psod riboE1 containing mScar-I reporter (KanR, integrating vector with pBR322 bom and rop sites) | (4) |
| pWSE8 | pARP100::*NtHalo-cmps4* | This study |
| pARP78 | pEMH120::*cmpL4* | This study |
| pARP116 | Derivative of pACM185; Psod riboE1 empty vector (KanR, pK-PIM derivative, theophylline inducible) | (4) |
| pWSE23 | pARP116::*NtHalo-cmps4* | This study |
| pWSE26 | pARP116::*NtHalo-cmps4-P80A* | This study |
| pWSE25 | pARP116::*NtHalo-cmps4-R118D* | This study |
| pWSE30 | pARP116::*NtHalo-cmps4-L136A* | This study |
| pWSE31 | pARP116::*NtHalo-cmps4-L136A-R118D* | This study |
| pWSE27 | pARP116::*NtHalo-cmps4-L136A-R118D-P80A* (*NtHalo-cmps4-mut3*) | This study |
| pWSE28 | pARP116::*NtHalo-cmps4-L136A-R118D-P80A-Q106F* (*NtHalo-cmps4-mut4*) | This study |
| pARP79 | pEMH120::*cmpL1* | This study |
| pARP103 | pEMH120::*NtALFA-cmpL1* | This study |
| pEWL54 | pTGR5(CamR)::Ptac-SSAP/SSB | (2) |
| pEWL74 | pHC632 derivative, contains LoxP71-KanR-LoxP66 region in MCS | (2) |
| PEWL89 | pCRD206(ApraR)::Psod-cre | (2) |

**Table S3.**
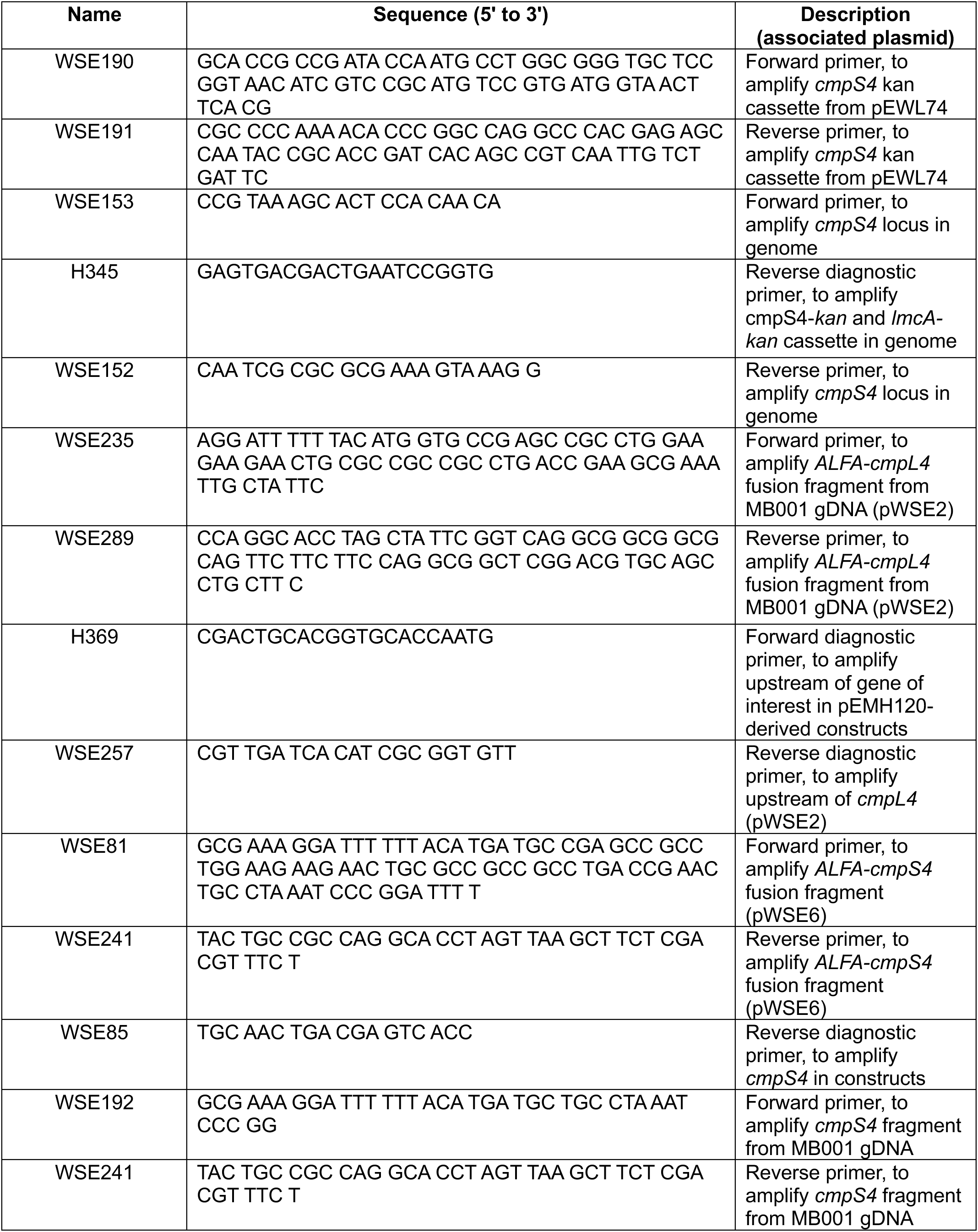
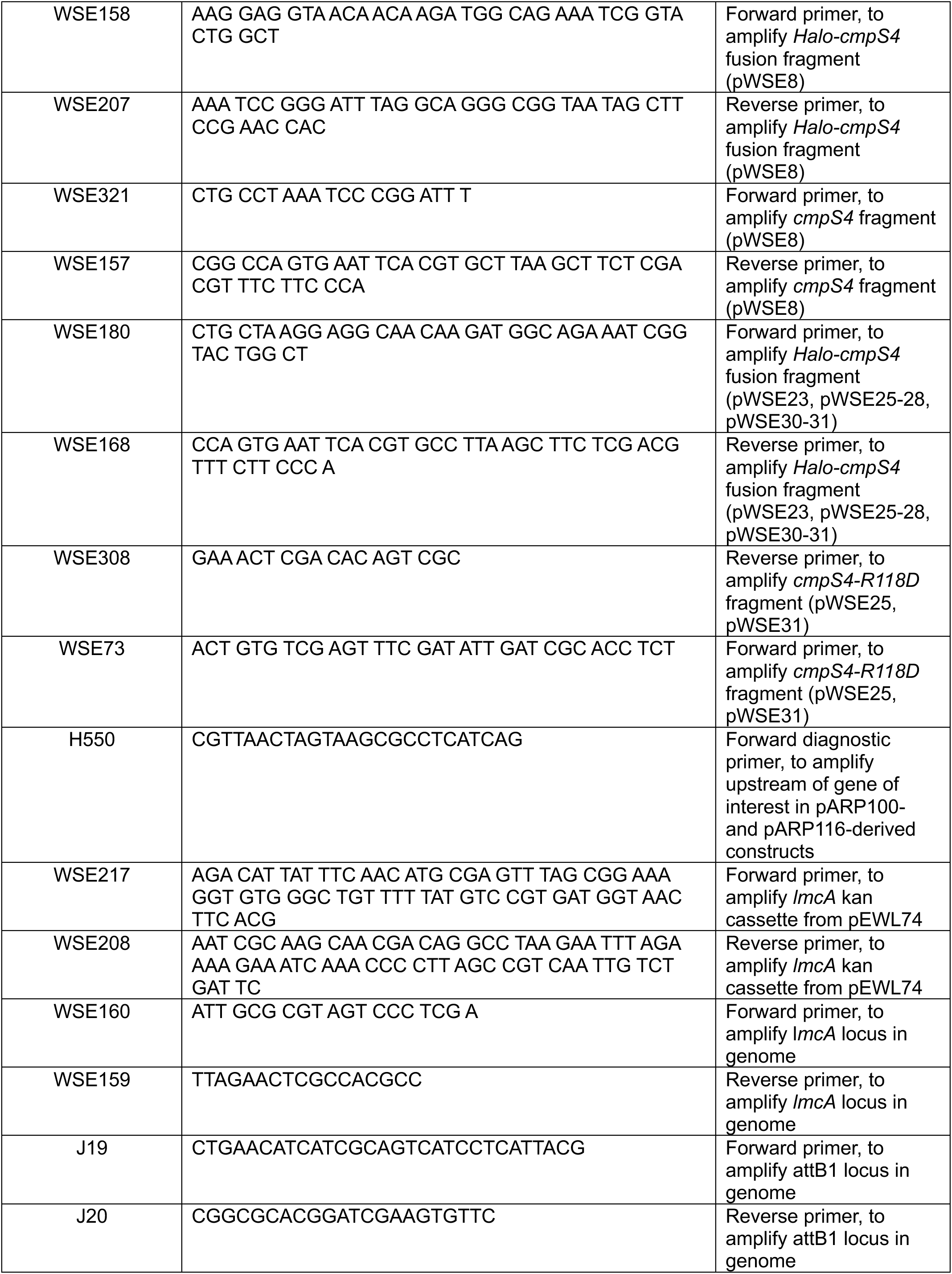
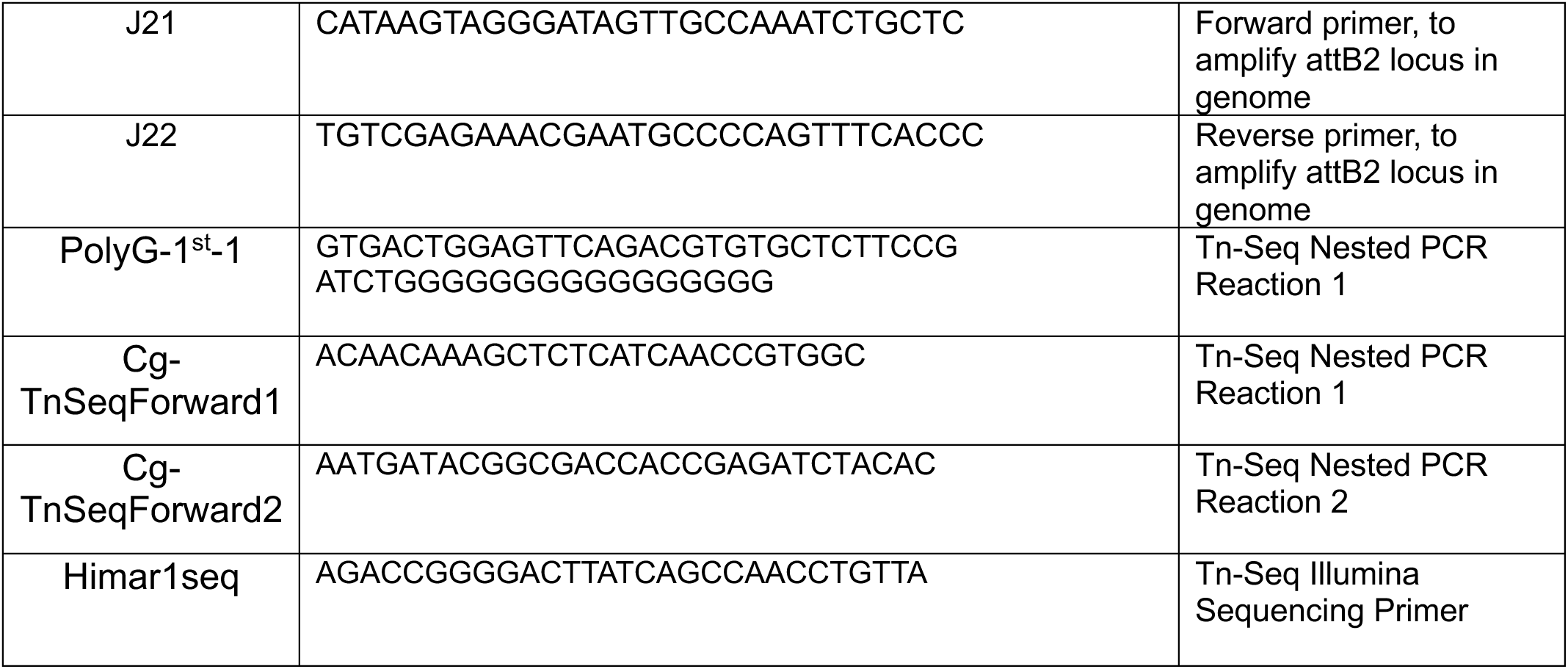
Primers used in this study.

**Table S4.**
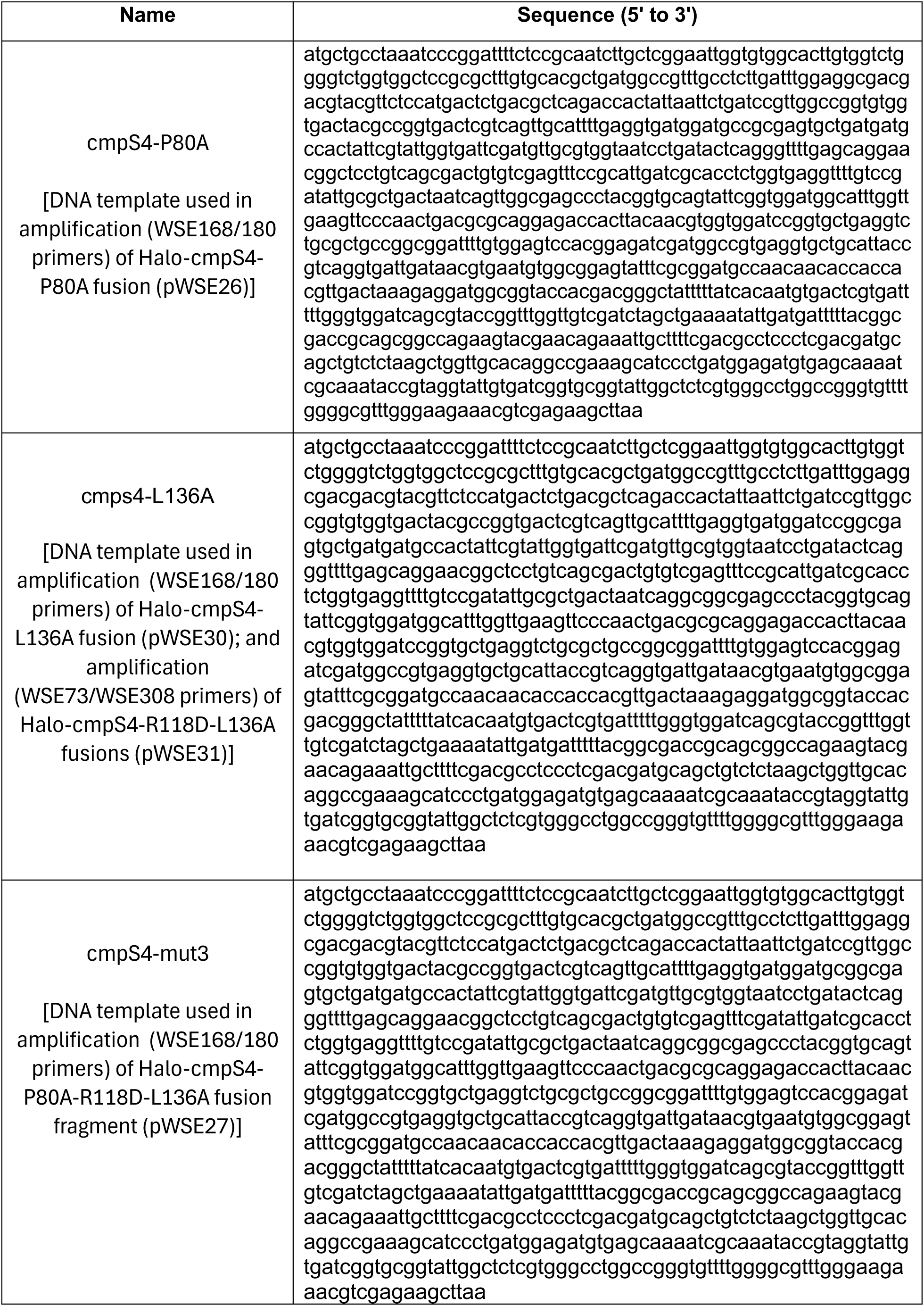
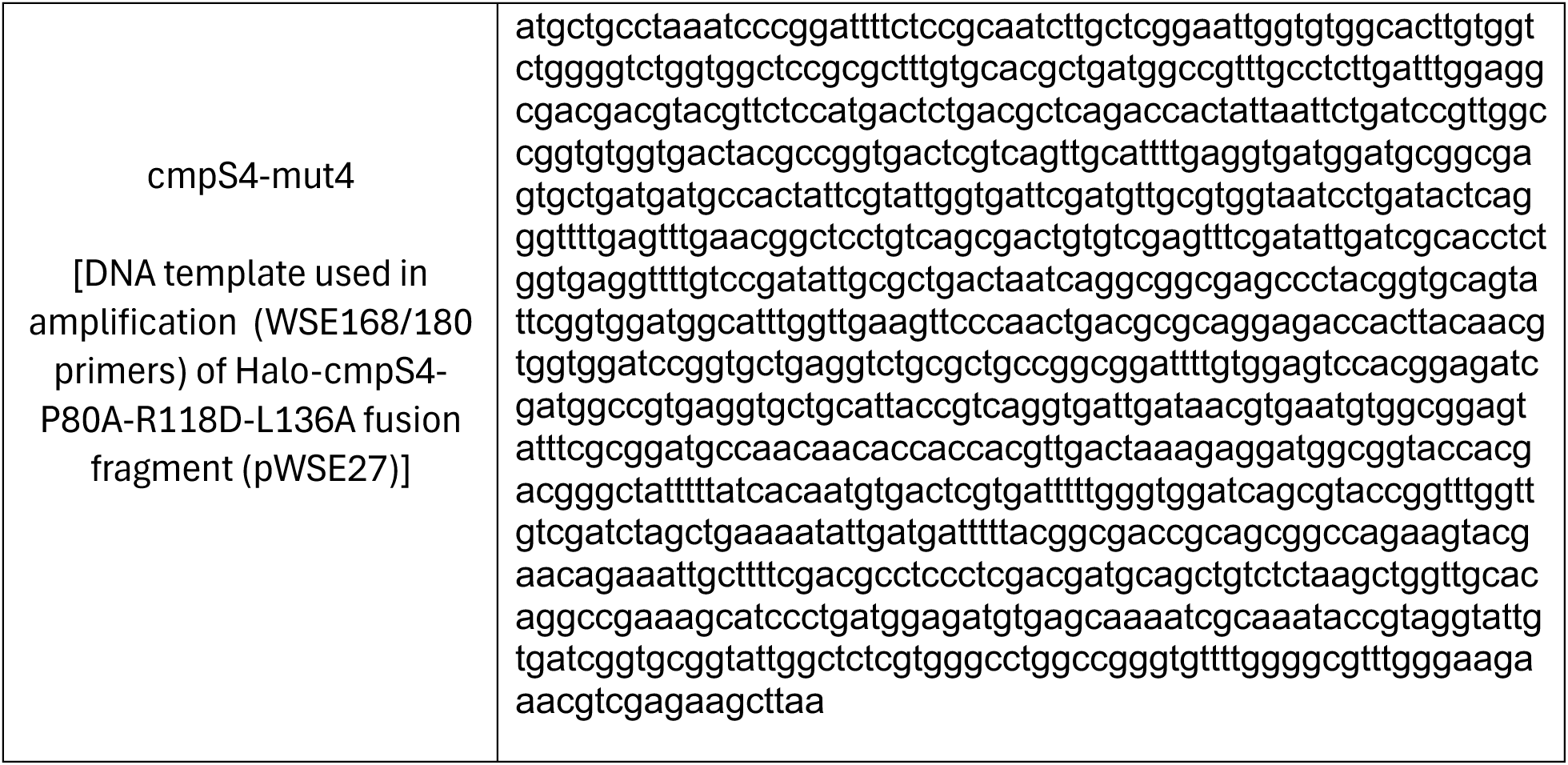
Gene Blocks used in this study.

